# An in vivo *Sleeping Beauty* transposon screen in ACI rats links *NFIA* and *NFIB* to estrogen-driven mammary tumorigenesis

**DOI:** 10.64898/2026.12.16.774604

**Authors:** Chigozie J. Samuel, Shreevathsa S. Chilkunda, Amit Pande, Satnam Singh, Andrea Schmitt, Sanum Bashir, Isabel Klinge, Aathma Bejoy, Sandra Neuendorf, Beatrice Heuser, Hanna Romanowicz, Norbert Hübner, Michael Bader, Zsuzsanna Izsvák

## Abstract

Although estrogen receptor alpha (ERα) drives ER-positive (ER+) breast cancer, the specific genetic alterations that facilitate estrogen-driven tumorigenesis remain incompletely defined. In this study, we established mammary-specific *Sleeping Beauty* (SB) transposon mutagenesis in August Copenhagen Irish (ACI) rats, a model of estrogen-induced mammary tumorigenesis, to screen for genes that facilitate ERα-driven breast tumor development. Mutagenesis promoted mammary tumor formation and revealed recurrent disruptive insertions in *Nfia* and *Nfib*. In human primary luminal breast tumors *NFIA* and *NFIB* were frequently affected by shallow deletions associated with reduced mRNA abundance, consistent with lower gene dosage. CRISPR-mediated knockout, transcriptomic and chromatin profiling, and functional assays revealed overlapping but distinct functions for *NFIA* and *NFIB*. Their loss altered overlapping gene sets associated with genome maintenance and estrogen responsiveness, often acting in opposite directions on shared targets in MCF10A cells. *NFIA* loss altered cell-cycle distribution in MCF10A cells and increased estradiol-induced expression of selected ER target genes in MCF7 cells. *NFIB* loss produced a reversible epithelial-mesenchymal transition (EMT)-like phenotype in MCF10A cells and increased migration in MCF7 cells. *NFIB* additionally supported basal interferon-associated transcription in MCF7 cells. These findings nominate *NFIA* and *NFIB* as candidate suppressors of estrogen-driven mammary tumorigenesis and define distinct roles in mammary epithelial and breast cancer cells.

## Introduction

Estrogen receptor-positive (ER+) breast cancer is the most common breast cancer subtype, accounting for approximately 70-80% of the 2.3 million new breast cancer cases diagnosed globally each year (1,2). These tumors express estrogen receptor alpha (ERα), a ligand-activated transcription factor that controls estrogen-responsive transcription and supports tumor proliferation and survival. This dependence has made ERα a principal therapeutic target, and endocrine therapies that inhibit estrogen production or ER activity have substantially improved patient outcomes (3,4). Nevertheless, resistance, recurrence and progression remain major clinical challenges, reflecting the ability of ER+ cancers to exploit altered ER regulation and cooperating oncogenic pathways. Although ER signaling has been studied extensively, how physiological estrogen-responsive transcription in normal mammary epithelium becomes reconfigured into oncogenic programs during tumor initiation remains incompletely understood. Defining the genes and transcriptional regulators that govern this transition could reveal therapeutic vulnerabilities within or alongside the estrogen-signaling network, including targets that do not depend on direct ER blockade. Addressing this gap requires models that capture estrogen-driven tumor initiation and maintenance under physiologically relevant hormonal conditions.

Mouse models have been central to our understanding of breast cancer biology, and genetically engineered models and xenografts have provided important insights into ER function (5–8). However, they have limitations when the aim is to study *de novo* estrogen-driven mammary tumorigenesis. Many ER+ human tumors and cell lines require continuous estradiol supplementation to grow efficiently in standard immunodeficient mice, and this can introduce non-physiological hormonal conditions that influence both the host and the tumor (5,9,10). Therefore, modeling sustained hormone dependence in mice remains challenging.

For this reason, the August Copenhagen Irish (ACI) rat provides a useful complementary model. Ovary-intact female ACI rats are highly susceptible to mammary carcinogenesis following chronic exposure to 17β-estradiol (E2), with tumor incidence approaching 100% under established induction protocols (11). These tumors express ERα and progesterone receptor (PR), exhibit hormone-responsive characteristics, and share important features with human luminal breast cancers (11,12). Genetic linkage analyses of crosses between susceptible ACI rats and the resistant Copenhagen and Brown Norway strains have identified multiple quantitative trait loci, designated EMCA (estrogen-induced mammary cancer), that influence susceptibility to E2-induced mammary tumorigenesis (11,13–16). Several EMCA loci are syntenic with breast cancer risk regions identified by human genome-wide association studies (11,16), further supporting the relevance of the model to human disease. However, because most EMCA loci span multi-megabase intervals containing numerous candidate genes, the causal susceptibility genes remain largely undefined. Together, these features establish the ACI rat as a physiologically relevant system in which to investigate estrogen-driven mammary tumorigenesis and to identify novel estrogen-responsive genes and pathways that may represent new therapeutic targets in ER+ breast cancer.

To identify candidate genetic drivers of estrogen-induced breast cancer, we performed genome-wide mammary-specific *Sleeping Beauty* (SB) mutagenesis in ACI rat during chronic 17β-estradiol exposure, using the hyperactive SB100X transposase (17). Although, SB mutagenesis has been used extensively for cancer gene discovery in mice (18,19), this is, to our knowledge, the first study to apply this approach in the ACI rat. Analysis of common insertion sites in primary SB tumors identified recurrently selected candidate cancer genes, most notably the nuclear factor I family genes *Nfia* and *Nfib*. The transcription factors encoded by these genes regulate development, differentiation and tissue-specific gene expression (20,21) and have long been implicated in mammary gland development and mammary-specific transcription (22,23). Recent studies have identified *NFIA* and *NFIB* as context-dependent regulators of human cancer progression, with oncogenic or tumor-suppressive activities depending on the cellular lineage and molecular context (20,21). However, their functions in estrogen-driven mammary tumorigenesis remain poorly understood. We therefore investigated *NFIA* and *NFIB* in non-malignant mammary epithelial and breast cancer cell line models using integrated molecular and functional analyses, seeking to define their contributions to estrogen-driven breast cancer.

## Materials and Methods

### Animal Experiment

All animal work was approved by the Landesamt für Gesundheit und Soziales, Berlin, under licence number G014/14, and was performed in accordance with EU regulations and the German Animal Welfare Act. Rats were housed at the Max Delbrück Center under standard conditions with a 12 h light and 12 h dark cycle, controlled temperature and humidity, and free access to food and water.

Two transgenic ACI rat lines were generated by pronuclear injection for the Sleeping Beauty (SB100X) mutagenesis screen. The MSCV-T2/Onc line was generated using a linearized transgene fragment carrying the oncogenic SB transposon cassette and the MSCV 5′ LTR promoter/enhancer. Plasmid DNA was linearized by restriction digestion with *AseI* and *PvuI*, diluted in microinjection buffer, and injected into pronuclear-stage embryos derived from superovulated wild-type ACI rats.

The WAP-SB100X line was generated by co-injection of the pB-WAP-SB100X construct and PiggyBac transposase mRNA into pronuclear-stage embryos from wild-type ACI rats, enabling genomic integration of the transgene. In this line, expression of the hyperactive SB100X SB transposase is driven by the whey acidic protein (WAP) promoter to restrict transposase activity primarily to mammary epithelial cells. Injected embryos were transferred into pseudopregnant recipient females, and transgenic founders were genotyped using DNA from ear biopsies (see **Supplementary Methods**). Positive founder lines were subsequently bred to homozygosity.

To generate the double-transgenic animals used for the SB100X screen, we crossed male WAP-SB100X**^+/+^** rats with female MSCV-T2/Onc**^+/+^** rats. This produced WAP-SB100X**^+/-^**;MSCV-T2/Onc**^+/-^** offspring carrying both the mammary-specific SB100X transposase and the oncogenic SB transposon cassette. Mammary mutagenesis was induced in double-transgenic females at 9 weeks of age by surgical implantation of 3-cm Silastic tubing containing 27.5 mg 17β-estradiol (E2). Wild-type ACI females assigned to E2 treatment received the same implant at 9 weeks of age. Untreated double-transgenic and wild-type ACI females served as additional controls.

All groups were monitored from 9 weeks of age for up to 28 weeks. The event was first detection of a palpable mammary tumor. Animals without a palpable tumor were right-censored at early withdrawal or at the scheduled endpoint. Tumor counts included animals that completed follow-up or were euthanized after tumor detection. At necropsy, tumors were snap-frozen or homogenized in TRIzol and stored at -80 °C.

### Common Insertion Site Analysis

Transposon common insertion sites from 55 SB-induced mammary tumors were identified from single end reads containing transposon genome junctions using a custom Python pipeline. Processed junction reads were collapsed into unique genomic sequences while retaining read counts, then aligned to the rat reference genome (Rn6) using Bowtie2. Insertions were normalized for strand and junction orientation, then binned into 100 bp windows. Low frequency insertions representing less than one per 10,000 total reads were removed.

Common insertion sites were identified with a Poisson based model using Bonferroni correction across multiple genomic window sizes. Calls were cross checked by Gaussian kernel smoothing, gene-centered insertion scanning and Monte Carlo randomization. A region was retained as a CIS when it was detected by at least two independent approaches, passed a corrected p value threshold of 0.05 in the Poisson model, was supported by nearby gene annotation, and was absent or minimized in random insertion datasets. Candidate gene effects were inferred from insertion distribution and orientation across each locus.

To test for overrepresentation of the NFI gene family among the 20 CIS genes, we used a one-sided Fisher’s exact test with a background of 21,956 rat genes, including four NFI-family members.

### Histopathology

Tumors were fixed overnight at 4°C in 4% formaldehyde and embedded in paraffin. Fixed tissue sections were deparaffinized, rehydrated and stained with Hematoxylin and Eosin (H&E). H&E-stained tumor sections were evaluated by a pathologist using the WHO classification of human breast tumors as a comparative framework.

### Cell Lines and Hormone Treatment

MCF10A cells were maintained in DMEM F12 GlutaMAX supplemented with 5% horse serum, 20 ng/mL EGF, 500 ng/mL hydrocortisone, 100 ng/mL cholera toxin, 10 µg/mL insulin and 1% penicillin streptomycin. MCF7 and T-47D cells were cultured in DMEM F12 GlutaMAX with 10% FBS, 5 µg/mL insulin and 1% penicillin streptomycin. HCC70 cells were cultured in RPMI 1640 with 10% FBS and 1% penicillin streptomycin. All cells were maintained at 37 °C with 5% CO2.

For estrogen stimulation, MCF7 cells were hormone synchronized in phenol red free DMEM supplemented with 5% charcoal stripped FBS for 72 h with daily medium changes. Cells were reseeded in triplicate at 3×10^5^ cells per well in 6 well plates and treated for 24 h with 10 nM 17β estradiol, 10 nM 17β estradiol plus 1 µM fulvestrant or 0.3% DMSO

### CRISPR/Cas9 Genome Editing

*NFIA*- and *NFIB*-knockout clones were generated in MCF10A, MCF7 and HCC70 cells, and *NFIB*-knockout clones were generated in T-47D cells, using CRISPR-Cas9 ribonucleoprotein (RNP) editing, as previously described (24). Two sgRNAs per gene were used to excise 90-97 bp from exon 2. The sgRNAs were complexed with Alt-R S.p. HiFi Cas9 Nuclease V3 (Cat. #1081060, Integrated DNA Technologies) in Buffer R for 20 min at room temperature. Approximately 3 x 10⁵ cells suspended in Buffer R were then added to a final volume of 35 µL, yielding final concentrations of 5.7 µM for each sgRNA and 1.8 µM for Cas9. Approximately 10 µL aliquots were electroporated using cell-line-specific Neon pulse settings (**Supplementary Table S1**). Editing was assessed by PCR and Sanger sequencing and quantified using Inference of CRISPR Edits (ICE) (25). Single cell clones were isolated by limiting dilution and validated by sequencing and western blotting. sgRNAs and primers are listed in **Supplementary Table S2**

### In vitro *NFIB* Expression

Cells were co-transfected with a Sleeping Beauty transposon plasmid expressing wild-type human *NFIB* (RefSeq NM_001190737.2) and conferring puromycin resistance (pSB[Exp]-Puro-EF1A>hNFIB[NM_001190737.2]; VectorBuilder), together with an SB100X transposase-expression plasmid at a transposon-to-transposase plasmid mass ratio of 10:1. Transfection was performed using jetPRIME (cat. #101000046; Sartorius) at 2 µL reagent per 1 µg total plasmid DNA, according to the manufacturer’s protocol. Puromycin selection (0.6 µg/mL) was initiated 48 h after transfection and continued for 14 days to establish stable *NFIB*-expressing cell populations.

### Western Blotting

Cells were lysed in 80-150 µL RIPA buffer supplemented with protease inhibitor (cat. #A32955, ThermoFisher). Lysates were rotated for 30 min at 4 °C and cleared by centrifugation at 12,000 rpm for 20 min at 4 °C. Supernatants were transferred to fresh tubes on ice, and protein concentrations were measured using the Pierce BCA Protein Assay Kit (cat. #23225, ThermoFisher) according to the manufacturer’s protocol. Because NFIA and NFIB were weakly detectable at lower protein inputs, approximately 50 µg of total protein was loaded per lane for their detection, whereas 20 µg was loaded for other proteins. Proteins were denatured in 1× SDS loading buffer at 95 °C for 5 min and resolved on 4-20% polyacrylamide gels. Electrophoresis was performed at 80 V for 15 min and then at 110 V for at least 45 min. Separated proteins were transferred to PVDF membranes, blocked in 5% milk for 1 h, and then incubated with primary antibodies overnight at 4 °C. HRP-conjugated secondary antibodies were applied for 1 h at room temperature. Signals were visualized with ECL Prime on a ChemiDoc MP imaging system. Quantification was performed in ImageJ v1.54p. Antibodies used in this study are listed in **Supplementary Table S3**.

### qPCR, RNA Sequencing, and Differential Gene Expression Analysis

Total RNA was isolated from cells or tissues using the Direct-zol RNA Miniprep kit (cat. #R2050, Zymo Research), and RNA quality was assessed on an Agilent 2100 Bioanalyzer.

For qPCR, 1 µg RNA was reverse transcribed using the High-Capacity cDNA Reverse Transcription Kit (cat. #4368814, ThermoFisher). qPCR reactions were performed with Power SYBR Green PCR Master Mix (cat. #4367659, ThermoFisher) according to the instructions from the manufacturer with approximately 10 ng cDNA and 300 nM forward and reverse primers. Primer sequences are provided in **Supplementary Table S2**. Expression was calculated by the ΔΔCq method and normalized to *GAPDH* or rat *Gapdh*.

For RNA sequencing, library preparation and sequencing were performed by BGI Genomics on the DNBseq platform using 100 bp paired end reads with at least 67 million clean reads per sample. Raw reads were checked with FastQC v0.12.0, trimmed with Trimmomatic v0.36, quantified with Salmon v1.10.1, and analyzed with DESeq2 v1.44.0. Differential expression was defined by adjusted *p* < 0.05 and absolute log2 fold change ≥ 1.

### Chromatin Immunoprecipitation

Chromatin was prepared using the Chromatin EasyShear Kit Low SDS (cat. #C01020013, Diagenode). Approximately 10 million cells were crosslinked in 1% formaldehyde for 12 min at room temperature. Crosslinking was quenched with 125 mM glycine for 5 min. Chromatin was sheared on a Bioruptor Pico sonication device (Diagenode) for 5 to 9 cycles of 30 s ON and 30 s OFF.

Two biological replicates were processed for each transcription factor in each cell line. Immunoprecipitation was performed with the iDeal ChIP-seq Kit for Transcription Factors (cat. #C01010055, Diagenode) according to the manufacturer’s instructions. Each immunoprecipitation used sheared chromatin from approximately 8 million cells and 5 μg anti NFIA (cat. #HPA006111, Sigma) or anti NFIB (Cat. #HPA003956, Sigma) antibody bound to Protein A magnetic beads. Input chromatin was processed in parallel. DNA was purified using the DNA Clean and Concentrator Kit (cat. #D4011, Zymo Research) and checked on an Agilent Bioanalyzer.

ChIP enrichment was assessed at an NFI motif-containing region located 0.8 kb upstream of *GCHFR*, with exon 2 of *BRINP1* serving as a negative-control region. Primer sequences are provided in **Supplementary Table S2**.

ChIP sequencing libraries were prepared and sequenced by BGI Genomics on the DNBSEQ platform with 75 bp paired-end reads and at least 35.6 million fragments per replicate.

### ChIP Sequencing Analysis

FASTQ files were assessed with MultiQC and trimmed with Cutadapt. Reads were aligned to hg19 with Bowtie2 v2.5.4 using the very sensitive preset. SAM files were converted to sorted and indexed BAM files with SAMtools. PCR and optical duplicates were removed using Picard MarkDuplicates v4.0.11.0. Peaks were called with MACS3 v3.0.1 at q < 0.05. ENCODE hg19 blacklist regions were removed using BEDTools v2.31.0. Peaks were annotated with HOMER v5.1, and motif enrichment was performed with MEME ChIP from MEME Suite v5.5.8.

### Cell Cycle Analysis

Trypsinized cells were washed in PBS and fixed by dropwise addition of chilled 70% ethanol with vortexing followed by incubation for 1 h at -20 °C. Fixed cells were washed to remove ethanol and stained with a solution containing 50 µg/mL propidium iodide and 100 µg/mL RNase A for 30 min at 37 °C in the dark. Samples were filtered through 35 µm mesh caps and analyzed on a BD Fortessa flow cytometer. FlowJo v10.10.0 with the Watson pragmatic model was used to estimate G1, S and G2/M fractions.

### CellTiter-Glo Assay

MCF10A cells were seeded in triplicates at a density of 5,000 cells per well in 96-well plates. Cells were incubated for 24 h before addition of CellTiter Glo reagent (cat. #G7570, Promega). Luminescence was read on a Spark 10M multimode plate reader.

### Transwell Migration

Cells were grown to about 80% confluence, serum-starved overnight and seeded into 8 μm pore Transwell inserts (cat. #140629, Thermofisher) at 75,000 cells in 100 µl serum-free medium per insert. Approximately 600 µl complete medium with 10% FBS was placed in the lower chamber as the chemoattractant. After 48 h, cells were fixed in 4% formaldehyde. Non-migrated cells were removed from the upper membrane surface. Migrated cells on the lower membrane surface were stained with 0.2% (w/v) crystal violet, imaged on an EVOS FL system and counted in ImageJ from three fields per replicate.

### Actin Filament Staining

Cells **∼**70% confluent were fixed in 4% methanol free paraformaldehyde for 20 mins, permeabilized with 0.1% Triton X 100 for 5 min and co-stained with phalloidin conjugated to rhodamine (cat. #ab235138, Abcam) and Hoechst (1 µg/mL) for 1 h at room temperature. Fluorescence images were captured on an EVOS FL Colour imaging system. Cell scattering was quantified in ImageJ as median nearest-neighbor distance (NND) from a combined eight fields across 3 replicates per condition.

### Patient Data Retrieval and Survival Analysis

TCGA mRNA expression z-scores (relative to normal breast samples) and matched copy-number data for 696 luminal breast tumors were retrieved from cBioPortal (26). Normalized FPKM values from luminal and non-luminal breast tumors and normal breast tissue were retrieved from the GDC portal with TCGAbiolinks v2.30.4.

Kaplan-Meier survival analysis was performed using Kaplan-Meier Plotter (https://kmplot.com/analysis/index.php?p=service&cancer=breast) online. Relapse-free survival was analyzed for *NFIA* probe 226806_s_at and *NFIB* probe 213029_at. Patients were grouped by trichotomisation, comparing T1 against T3. ER and PR status were defined by immunohistochemistry.

### Statistical Analysis

Statistical analyzes were performed with GraphPad Prism v8.4.2 and R. Western blot quantification, where performed, used ImageJ v1.54p. Statistical tests are reported in the corresponding figure legends. The significance threshold was *p* < 0.05 unless otherwise stated. Multiple comparisons were adjusted with the Holm Šidák method where appropriate.

## Results

### Mammary gland-specific *Sleeping Beauty* mutagenesis accelerates estrogen-induced breast tumorigenesis in ACI rat

To ensure mammary-specific activation of the *Sleeping Beauty* (SB) system, the hyperactive SB Transposase (SB100X) was cloned downstream of a mammary gland specific Whey Acidic Protein (WAP) promoter. Rats carrying WAP-SB100X**^+/+^** were crossed with MSCV-T2/Onc**^+/+^** (27) rats to obtain WAP-SB100X**^+/-^**;T2/Onc**^+/-^** double-transgenic offspring (**Fig. 1A**). Insertional mutagenesis was induced in female offspring by surgical administration of 17β-estradiol. Double-transgenic rats without 17β-estradiol treatment, as well as wild-type ACI rats with or without 17β-estradiol treatment, were included as controls.

**Fig. 1.**
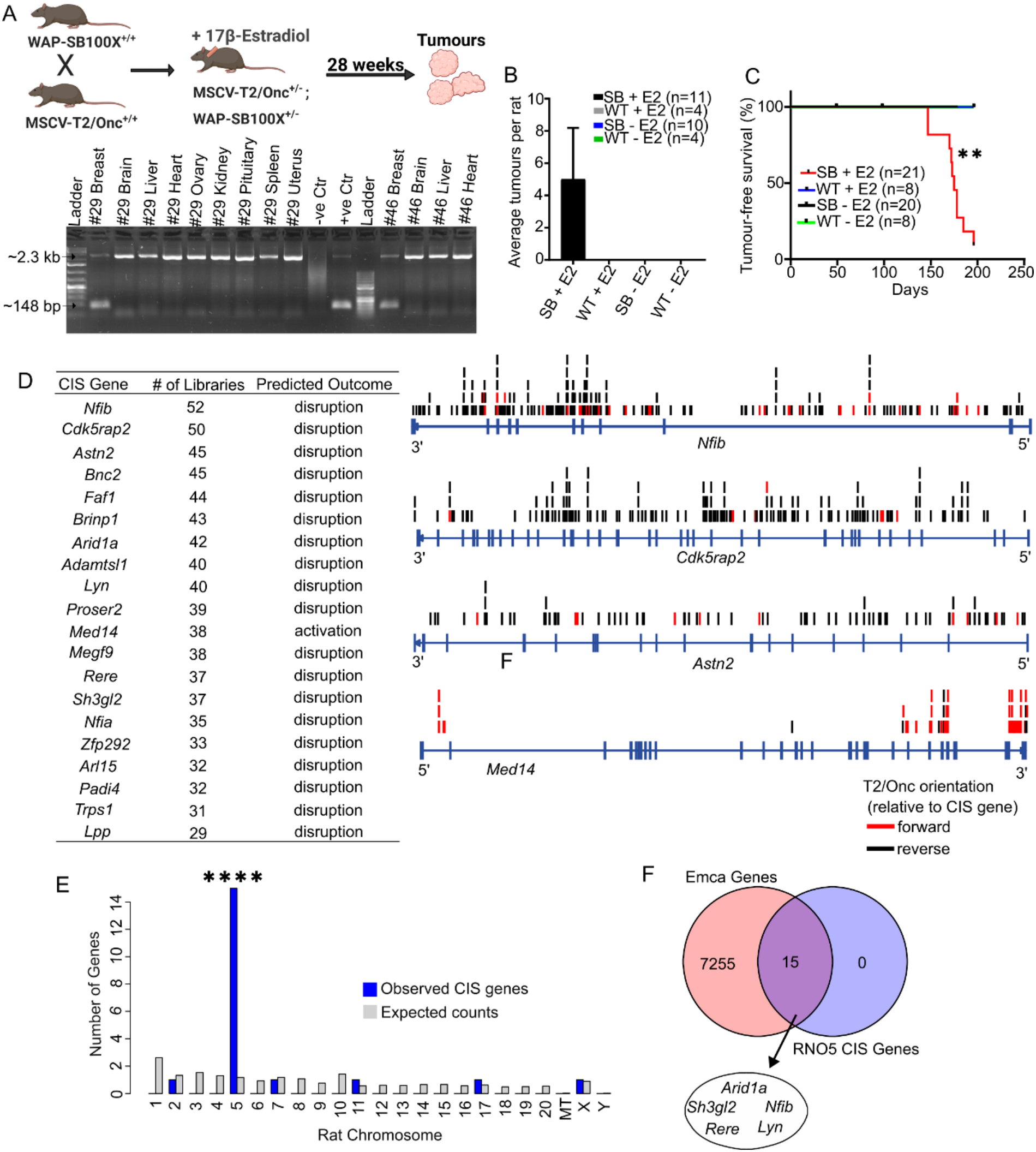
Mammary-specific Sleeping Beauty mutagenesis accelerates estrogen-induced mammary tumorigenesis and identifies RNO5-enriched common insertion sites. (**A**) Breeding and treatment strategy used to activate the Sleeping Beauty (SB100X) mutagenesis system in mammary epithelium of ACI rats, together with excision PCR confirming mammary-specific transposon mobilization. +ve Ctr, positive control; -ve Ctr, negative control. (**B**) Mean mammary tumor count per rat at necropsy among animals that completed the 28-week observation period or were euthanized earlier following detection of a palpable mammary tumor. (**C**) Kaplan-Meier estimates of time to first detection of a palpable mammary tumor. Tick marks indicate times at which one or more animals were right-censored \*\**p* < 0.01, log-rank Mantel-Cox test. (**D**) **Left**, common insertion site (CIS) genes identified from 55 SB-induced mammary tumors, ranked by number of tumor libraries in which insertions were detected, with predicted insertional outcome. **Right**, schematic of the distribution of transposon insertions on the top three CIS gene loci. (**E**) Chromosomal distribution of CIS genes compared with the expected distribution across the rat genome. Blue bars indicate observed CIS genes and grey bars indicate expected counts. \*\*\*\**p* < 0.0001, chi-squared test. (**F**) Overlap between RNO5 CIS genes and genes within documented estrogen-induced mammary cancer susceptibility (Emca) loci in the ACI rat. RNO5, rat chromosome 5; WT, wild type.

To confirm mammary-specific activity of the SB system, we performed excision PCR on DNA extracted from multiple tissues of 17β-estradiol-treated double-transgenic rats, including mammary gland, ovary, brain, kidney, liver, spleen, pituitary gland, heart, and uterus. DNA containing a mobilized transposon from a previously characterized animal served as a positive control. As expected, the non-excised T2/Onc product (∼2.3 kb) was detected in all tissues examined. In contrast, the 148-bp excision product was detected exclusively in mammary tissue and in the positive control sample (**Fig. 1A**).

SB-active rats frequently developed multiple lesions, with an average of 4.5 tumors per rat **(Fig. 1B**), and median time to first palpable mammary tumor of 175 days (**Fig. 1C**). In contrast, no tumors were observed in control animals.

To characterize the phenotypic features of SB-induced tumors, we evaluated their histology and transcriptomic profiles. Because most tumors were small and were used entirely for DNA extraction and subsequent mapping of transposon insertion sites, these analyses were restricted to tumors with sufficient tissue available. Histopathological assessment of H&E-stained sections from three SB tumors classified the three tumors as grade 2 infiltrating duct carcinoma of no special type (NST), grade 2 infiltrating duct carcinoma NST with papillary morphology, and grade 3 secretory carcinoma, respectively (**Supplementary Fig. S1 A-C**). RNA was isolated from eight SB tumors of which five yielded RNA of sufficient quality for RNA-seq. The five tumors showed coordinated expression of luminal epithelial markers and established estrogen-responsive genes (**Supplementary Fig. S1D**), consistent with retention of luminal identity and estrogen-responsive transcriptional characteristics.

### Identification of common insertion sites

Transposon integration sites from 55 rat mammary tumors were PCR-amplified and sequenced. To identify common insertion sites (CIS), we implemented a custom analytical pipeline in which CIS were detected using a Poisson model and cross-validated by Gaussian kernel smoothing, gene-centric CIS scanning, and Monte Carlo simulations. CIS were retained if they were consistently identified by at least two independent methods, passed a Bonferroni-corrected p-value threshold of 0.05 under the Poisson model, were supported by gene-centric annotation, and were absent or minimized in Monte Carlo-derived random datasets.

The analysis identified 20 CIS corresponding to 20 rat genes. We manually grouped the genes as predicted oncogenic or suppressor-like candidates based on whether T2/Onc insertions were distributed across the gene body, indicating gene-disruptive events, or clustered at discrete regions in the forward orientation, indicating gene activation. Of the 20 genes, 19 including the top three frequently hit genes (**Fig. 1D**) showed insertion patterns compatible with disruptive, suppressor-like selection, whereas *Med14* was the only gene with hotspot forward insertions (**Fig. 1D**) indicative of gene activation. Because the screen was overwhelmingly dominated by disruptive events and because *Med14* lacked additional supporting evidence from recurrent copy-number alteration analyses, we focused subsequent studies on recurrent suppressor-like candidates.

### Most candidate genes map to ACI rat EMCA susceptibility loci on chromosome 5

We observed a marked clustering of CIS genes on rat chromosome 5 (RNO5), with 15 of the 20 CIS genes mapping to this chromosome (**Fig. 1E**). Importantly, the T2/Onc launchpad was mapped to RNO1 (**Supplementary Fig. S2**), thus the CIS clustering on RNO5 cannot be explained by local hopping (28,29).

Notably, all 15 RNO5-associated CIS genes showed insertion patterns compatible with disruption. This enrichment is biologically compelling because previous work on estrogen-induced mammary tumors in the ACI rat identified loss of the entire RNO5 among the most frequent copy number alteration in these tumors (12). To further assess the relevance of this enrichment, we queried the rat genome database (30) for known estrogen-induced mammary cancer (EMCA) susceptibility loci in the ACI rat. RNO5 harbored five of the 11 documented EMCA loci, and notably, all 15 CIS genes on RNO5 overlapped these susceptibility regions (**Fig. 1F**). Among these were the top-ranked candidates *Nfib* and *Lyn*, as well as *Arid1a*, *Sh3gl2*, and *Padi4*, whose human orthologues have all been functionally linked to breast cancer. *NFIB* overexpression and activating *LYN* D189Y mutation have been implicated in estrogen-independent growth of breast cancer cells (31,32) whereas tumor-suppressive functions have been reported for *ARID1A*, *SH3GL2*, and *PADI4* in ER+ breast cancer models (33–35).

Recognising that tumorigenesis in the ACI rat model is driven by chronic 17β-estradiol exposure, we next examined whether identified RNO5 CIS genes participate in estrogen-regulated transcription. We compiled a reference list of E2-responsive genes from published transcriptional profiling studies of ER+ breast cancer cell lines treated with E2 (36–39). By cross-referencing the CIS orthologues with this list and incorporating our qPCR results from MCF7 cells, we identified seven orthologues with evidence of E2 responsiveness (**Supplementary Table S4**).

Together, our SB screen identifies RNO5 as a hotspot for candidate drivers of E2-induced mammary tumorigenesis in the ACI rat. By identifying individual candidate genes within its mapped EMCA susceptibility regions, the screen adds gene-level resolution to earlier locus-level findings.

### Relevance of RNO5 CIS genes in human luminal breast cancer

To assess the human relevance of RNO5 CIS genes, we analyzed their genomic and transcriptomic alteration status in luminal breast cancers from The Cancer Genome Atlas (TCGA) focusing on 11 RNO5-associated CIS genes whose human orthologues have not been functionally linked to ER+ breast cancer, or whose reported roles in this disease conflict with the disruptive pattern observed in our screen. Human orthologues of these genes were mapped to multiple chromosomal arms including 1p (*NFIA* and *RERE*), 6q (*ZNF292*), 8q (*LYN*), 9p (*NFIB*, *ADAMTSL1*, and *BNC2*), and 9q (*BRINP1*, *CDK5RAP2*, *MEGF9*, and *ASTN2*). Recurrent coding mutations were uncommon among the CIS orthologues, with the exception of *ZNF292*, which harbored truncating mutations in approximately 1% (7/696) of tumors.

Transcriptomic analysis showed dysregulation of all 11 genes in tumors relative to normal breast tissue, with most genes showing an overall trend toward downregulation across the cohort (**Fig. 2A**). This pattern broadly aligns with the disruptive effects inferred from the SB screen.

**Fig. 2.**
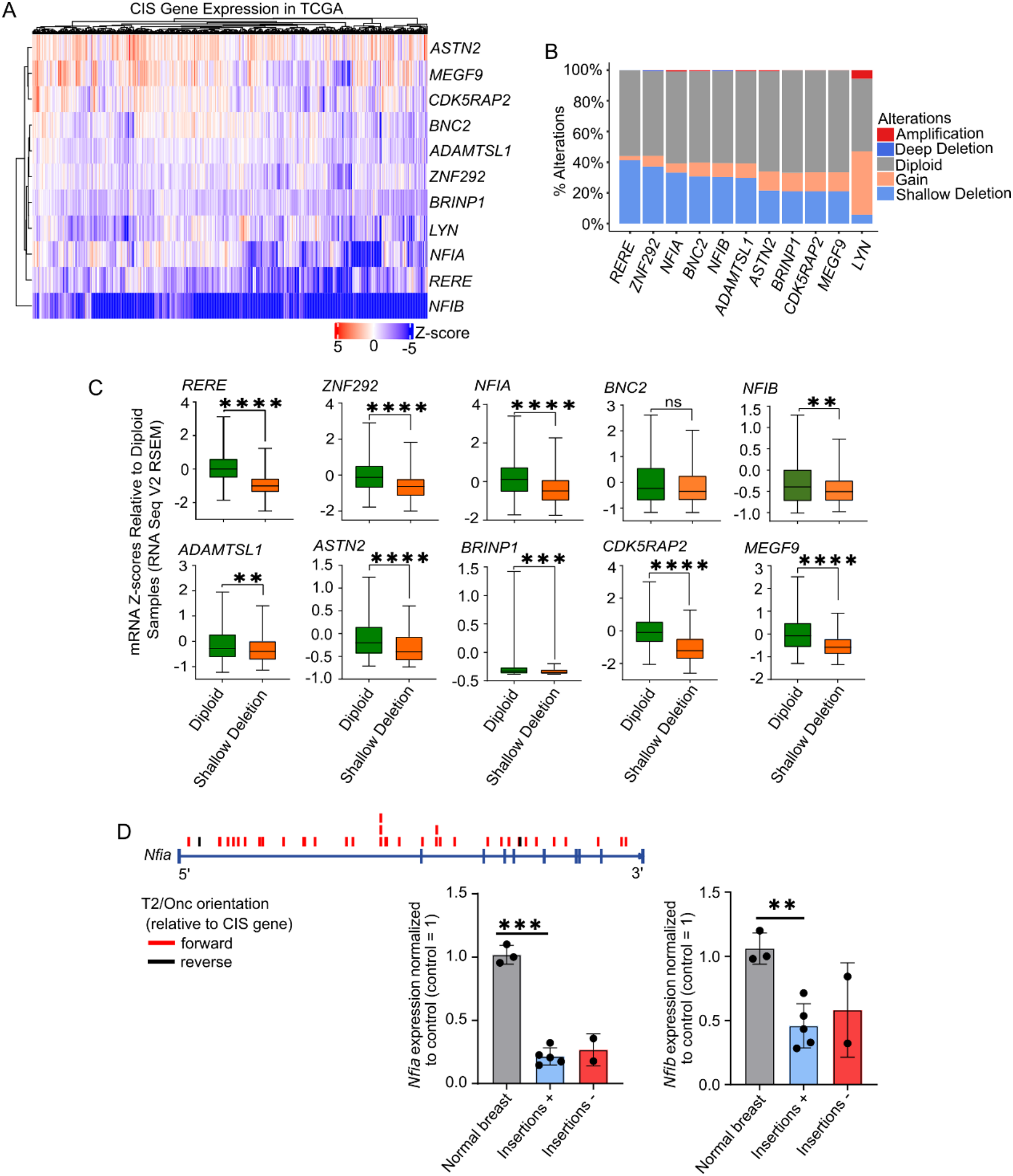
RNO5 CIS-gene orthologues are recurrently altered in patient tumors. (**A**) Heatmap showing transcript abundance of the indicated CIS-gene orthologues in TCGA luminal breast tumors, displayed as z-scores. (**B**) Stacked bar plot showing GISTIC putative copy-number alteration frequencies for the RNO5 CIS-genes in TCGA luminal breast cancers. n = 696. (**C**) Comparison of mRNA abundance of RNO5 CIS-genes in shallow-deletion and diploid luminal tumors. \*\*\*\**p* < 0.0001, \*\*\**p* < 0.001, \*\**p* < 0.01, ns, non-significant, two-tailed Mann-Whitney U test. (**D**) Distribution of SB insertions across *Nfia*, and qPCR analysis of *Nfia* and *Nfib* mRNA expression in normal mammary tissue (n = 3) and representative SB tumors with (n = 5) or without (n = 2) insertions in the corresponding gene. Bars represent mean ± SD of expression levels normalized to normal controls (2**^-ΔΔCt^**), with *Gapdh* as endogenous control. \*\*\**p* < 0.001, \*\**p* < 0.01, by a two-sided Welch’s t-test.

Analyzing putative copy-number profiles by GISTIC revealed frequent single-copy deletions in the 11 CIS orthologues. These deletions were observed in at least 20% of samples, in 10 of the 11 CIS genes (**Fig. 2B**). Across these 10 CIS orthologues, deletions were consistently more common than gains, typically occurring in at least 20% of samples compared with no more than 9% for gains, compatible with copy-number-associated dosage reduction. The most frequently deleted genes were *RERE* (41%), *ZNF292* (37%), *NFIA* (33%), *BNC2* (31%) and *NFIB* (30%). In contrast, *LYN* showed predominant copy-number gains rather than losses (41% versus 6%). Notably, for nine of the ten frequently deleted orthologues, shallow deletion was associated with significantly lower mRNA abundance, with only *BNC2* showing no relationship between deletion and transcript abundance (**Fig. 2C**). The predominance of shallow over deep deletions, together with lower mRNA abundance in deletion-bearing tumors, is compatible with partial dosage reduction. Collectively, nine CIS orthologues showed concordant shallow deletion and reduced mRNA abundance in human luminal tumors.

### Members of the nuclear factor I transcription factor family, *Nfib* and *Nfia*, are frequently disrupted in rat SB tumors

To prioritize CIS genes in SB tumors, we ranked them by a clonal selection score (CSS), calculated for each gene as the fraction of the 55 tumor libraries with a detected insertion multiplied by the log_10_ of the mean insertion read count (**Supplementary Table S5**). *Nfib* emerged as the leading candidate by CSS and was targeted in 52 of 55 tumors (94.5%). Although *Nfia*, a paralog of *Nfib* ranked substantially lower by CSS, it was also recurrently targeted, with insertions detected in 35 of 55 tumors (64%). The unbiased recovery of two of the four nuclear factor I (NFI) transcription factor family members represented significant enrichment of the NFI family (Fisher’s exact test, *P* = 4.72 × 10^-6^). This family-level convergence, together with established roles of NFI factors in mammary biology and estrogen-responsive transcription (22,23,31), prompted us to prioritize *Nfia* and *Nfib* for independent functional characterization.

Similar to the insertion pattern observed for *Nfib* (**Fig. 1D**), *Nfia* insertions were distributed across the gene body (**Fig. 2D**), consistent with selection for gene disruption. All 35 SB tumors harboring *Nfia* insertions also contained *Nfib* insertions. We also found that shallow deletions of *NFIA* and *NFIB* co-occurred more often than expected by chance in TCGA luminal breast tumors (Fisher’s exact test, *P* < 0.001; **Supplementary Table S6**). These observations show that alterations of both paralogues can occur in the same tumors. qPCR analysis of seven SB tumors, including five harboring insertions in both genes, showed reduced *Nfia* and *Nfib* expression relative to normal mammary tissue in both insertion-positive and insertion-negative tumors (**Fig. 2D**). The recurrent insertion patterns and the human copy-number-expression associations nominated both genes for investigation as candidate tumor suppressors in ER+ breast cancer.

The identification of *NFIB* as a candidate tumor suppressor contrasted with previous reports of oncogenic activity in both ER+ and ER− breast cancers (40–42). These opposing observations suggested that *NFIB* function may be context- or dosage-dependent and motivated further investigation of both NFI paralogues across mammary epithelial and breast cancer models.

### *NFIA* and *NFIB* regulate overlapping genome-maintenance and estrogen-response-associated gene sets

To define the regulatory programs associated with *NFIA* and *NFIB* loss, we combined CRISPR-mediated knockout (KO) and RNA-seq in non-malignant human mammary epithelial cells (MCF10A), ER+ MCF7 breast cancer cells and HCC70 triple-negative breast cancer cells. For each gene and cell line, three independent KO clones were isolated and validated via western blotting (**Fig. 3A**). ChIP-seq for NFIA and NFIB was performed in MCF10A and HCC70 cells, and for NFIA in MCF7 cells. Publicly available NFIB ChIP-seq data for MCF7 cells were obtained from the ENCODE database (ENCFF817RST).

**Fig. 3.**
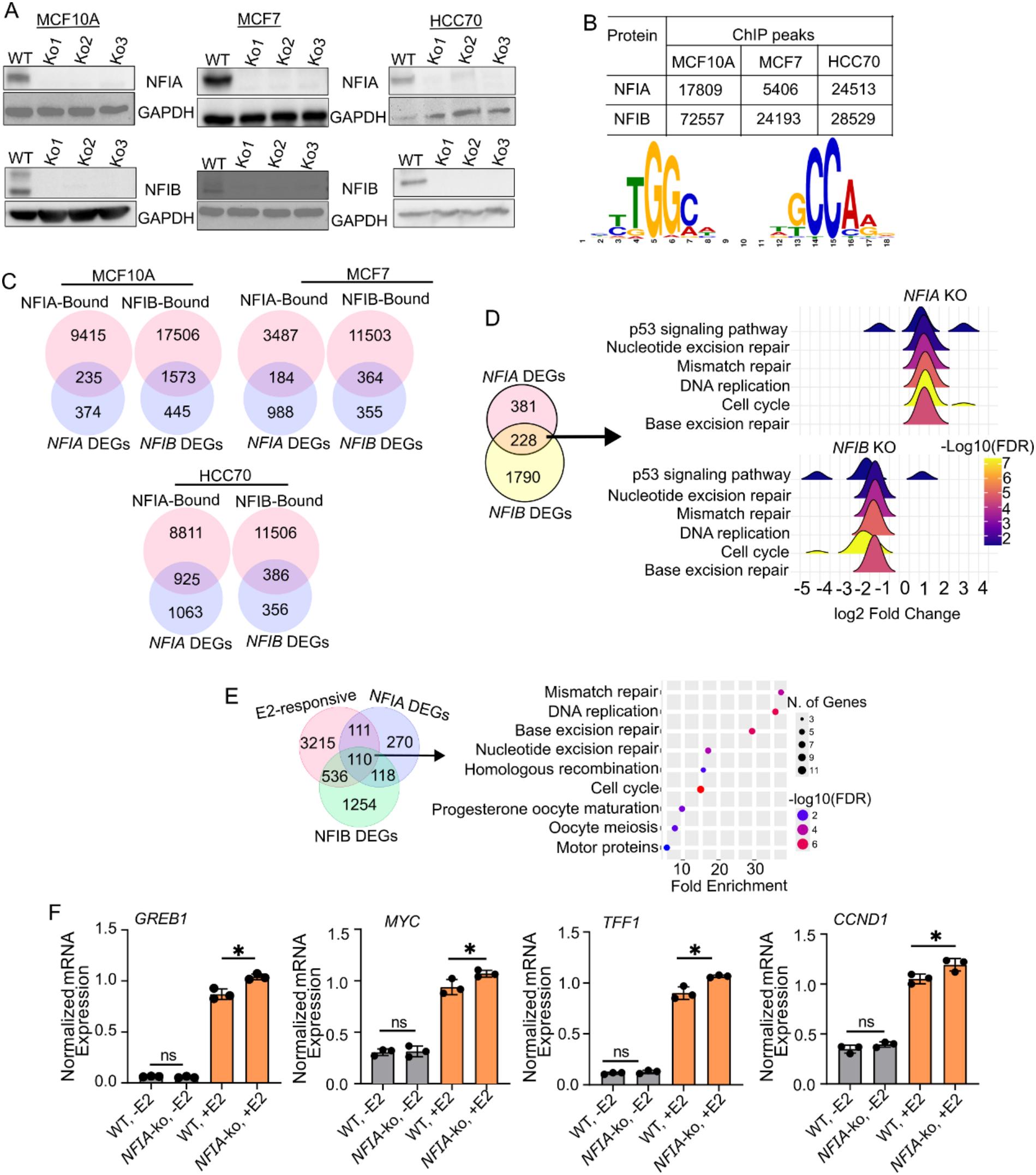
Integrated RNA-seq and ChIP-seq analysis defines *NFIA*- and *NFIB*-associated transcriptional programs in non-tumorigenic and breast cancer cell models. (**A**) Western blot validation of NFIA and NFIB loss in independent CRISPR-Cas9 knockout clones generated in MCF10A, MCF7, and HCC70 cells. (**B**) Summary of NFIA and NFIB ChIP-seq peak numbers in wild-type MCF10A, MCF7 and HCC70 cells, with representative enriched NFI-family DNA-binding motifs. (**C**) Overlap between NFIA- or NFIB-bound genes and differentially expressed genes (DEGs) after knockout in each cell line. Putative regulatory targets were defined as DEGs with nearby NFIA or NFIB occupancy. (**D**) Venn diagram showing the number of common *NFIA*- and *NFIB*-regulated DEGs in MCF10A cells and merged ridgeline plot showing opposite shifts in log2 fold-change distributions across shared enriched pathways following *NFIA* loss (top) and *NFIB* loss (bottom). (**E**) Intersection of E2-responsive genes, *NFIA*-regulated DEGs and *NFIB*-regulated DEGs in MCF10A cells, with enrichment analysis of the triple-overlap gene set. (**F**) qPCR analysis of canonical ER target genes in wild-type and *NFIA*-knockout MCF7 cells with or without E2 stimulation. Mean ± SD; n = 3. \**p* < 0.05, Student’s t-test. E2, 17β-estradiol; Ko, knockout; DEG, differentially expressed gene; FDR, false discovery rate; WT, wild type.

Across the three cell lines, ChIP-seq identified substantially more peaks for NFIB than for NFIA, although peaks for both factors were enriched for a common NFI-family motif (**Fig. 3B**). Their genomic distributions were broadly similar across cellular contexts, with intergenic and intronic regions together accounting for approximately 79-86% of peaks. Individually, 37-42% of peaks were intergenic and 37-44% were intronic, whereas 9-14% mapped to promoter/TSS regions (**Supplementary Fig. S3**). NFIA and NFIB occupancy therefore occurred predominantly outside annotated promoters. To identify putative direct targets of NFIA or NFIB across the three cell lines, we intersected the differentially expressed genes (DEGs) identified by RNA-seq with the genes assigned to ChIP-seq peaks (**Fig. 3C**).

The broader NFIB genomic occupancy was accompanied by more extensive transcriptional effects. In MCF10A cells, functional enrichment analysis showed that *NFIA* loss predominantly affected genome-maintenance programs, including DNA replication, DNA repair and cell-cycle regulation, whereas *NFIB* loss affected these same programs alongside a substantially broader set of additional pathways (**Supplementary Tables S7 & S8**). Gene ontology (GO) analyses further highlighted links to epithelial organization, cell adhesion and extracellular matrix programs in both knockout datasets (**Supplementary Tables S7 & S8**), suggesting that *NFIA* and *NFIB* also influence related epithelial-homeostasis processes

Notably, initial inspection revealed that multiple genes contributing to the shared genome-maintenance programs were upregulated following *NFIA* loss but downregulated following *NFIB* loss. Given previous evidence that *NFIA* and *NFIB* can share regulatory targets in other cellular contexts (43,44), this opposing regulatory pattern prompted us to examine whether the two transcription factors affected common genes within these programs. Intersection of the DEG sets identified 228 shared genes (**Fig. 3D, left panel**). These shared genes were enriched for the same genome-maintenance programs, which shifted towards upregulation following *NFIA* loss and downregulation following *NFIB* loss (**Fig. 3D, right panel**). Across all 228 shared DEGs, 195 (85.5%) changed in opposite directions (**Supplementary Table S9**).

Beyond these genome-maintenance pathways, assessment of the enriched GO terms and MSigDB gene sets among the 228 shared genes also revealed estrogen-response-related signatures (**Supplementary Table S9**). Because MCF10A cells lack functional ER signaling, this raised the possibility that *NFIA* and *NFIB* independently regulate genes associated with the estrogen-responsive transcriptional network. Comparison with our curated reference set of E2-responsive genes showed that 36.3% of *NFIA* DEGs, 32.0% of *NFIB* DEGs and 48% of the shared DEGs (110/228) had previously been characterized as estrogen responsive (**Fig. 3E, left panel**). These 110 estrogen-responsive shared genes were enriched for genome-maintenance functions (**Fig. 3E, right panel**). Together, these results show that *NFIA* and *NFIB* exert predominantly opposing effects on a shared set of genes in mammary epithelial cells, including genes involved in genome maintenance and estrogen-responsive transcription.

### *NFIA* modulates estrogen transcriptional output

The overlap with previously annotated estrogen-responsive genes within the shared *NFIA*/*NFIB*-regulated genome-maintenance program in ER-negative (ER-) MCF10A cells prompted us to examine whether these NFI paralogues also intersect with estrogen-responsive transcription in an ER-competent context. In MCF7 cells, DEGs resulting from loss of either *NFIA* or *NFIB* were significantly enriched for estrogen-response gene sets (**Supplementary Tables S10; S11**), extending the association between both factors and the estrogen-responsive transcriptional network to an ER+ context. However, unlike the MCF10A context, the estrogen-responsive DEGs in MCF7 cells did not show significant enrichment for genome-maintenance functions.

Given previous evidence that *NFIB* modulates transcriptional responses to estrogen (31), we asked whether *NFIA* has a similar role in MCF7 cells. Although *NFIA* was absent from our literature-curated set of estrogen-responsive genes, qPCR showed that 17β-estradiol increased its mRNA abundance (**Supplementary Fig. S4A**). The same treatment reduced *NFIB* mRNA, confirming its previously annotated estrogen responsiveness (**Supplementary Fig. S4B**). To determine whether *NFIA*, in turn, modulates estrogen-induced transcription, we measured the expression of four canonical ER target genes including *MYC*, *GREB1*, *TFF1*, and *CCND1* in MCF7 cells lacking *NFIA*. Deletion of *NFIA* modestly increased the expression of all four genes after estradiol stimulation (**Fig. 3F**), suggesting that estrogen-induced *NFIA* expression potentially contributes to negative feedback that restrains ER transcriptional output.

### *NFIA* loss disrupts proliferative homeostasis and promotes G2/M accumulation in non-malignant mammary epithelial cells

Beyond its effects on estrogen-responsive transcription, *NFIA* loss in MCF10A cells was accompanied by coordinated upregulation of genes involved in cell-cycle and genome-maintenance program. Several of the dysregulated genes contributing to these programs, including *CDC7*, *GINS2*, *MKI67*, *BUB1B*, *PLK1* and *WEE1*, were associated with NFIA-occupied regulatory regions (**Fig. 4A**), identifying them as putative direct NFIA targets. Given the roles of these genes in DNA replication and mitotic progression, we asked whether their coordinated upregulation was accompanied by increased proliferative activity. Instead, cell viability was reduced by approximately 13-17% in *NFIA*-knockout cells relative to wild-type cells (**Fig. 4B**). Functional enrichment analysis of the broader set of ChIP-associated DEGs further showed enrichment of the Hallmark E2F targets, G2/M checkpoint, DNA repair and mitotic spindle gene sets (**Fig 4C**), supporting the involvement of *NFIA* in regulating components of the cell-cycle and genome-maintenance machinery.

**Fig. 4.**
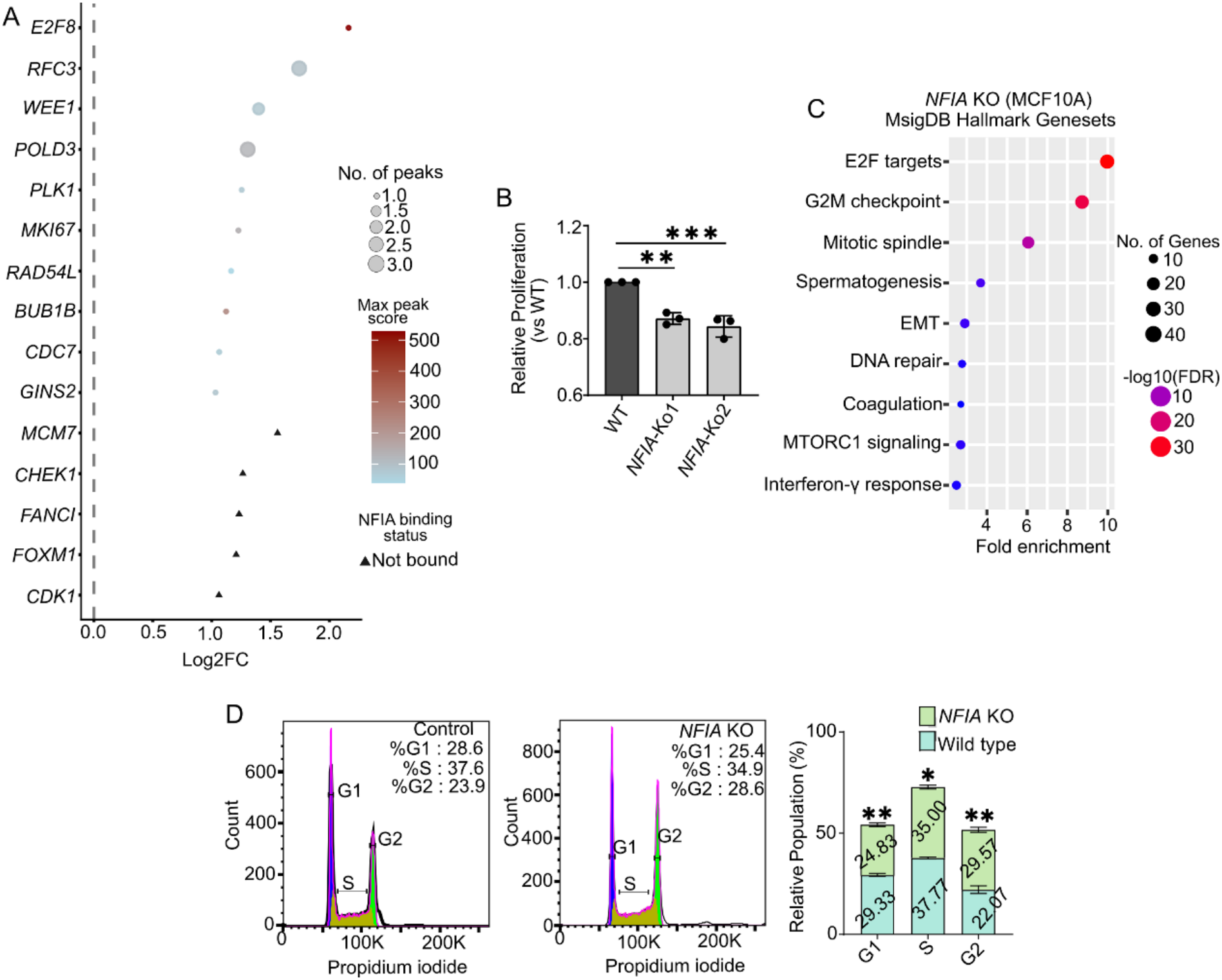
NFIA loss promotes G2/M accumulation in non-malignant mammary epithelial cells (**A**) Dot plot showing elevated expression of cell-cycle- and genome-maintenance-associated genes including putative regulatory targets of NFIA in *NFIA*-knockout MCF10A. (**B**) Relative cell viability of independent *NFIA*-knockout MCF10A clones compared to wild-type. CellTiter-Glo luminescence values were normalized to WT, and each dot represents the ratio from one independent experiment (n = 3). Mean ± SD. \*\**p* < 0.01, \*\*\**p* < 0.001, by Welch’s unpaired t-test with Holm-Šidák correction. (**C**) Functional enrichment analysis of NFIA-bound DEGs in MCF10A cells (**D**) Representative propidium iodide cell-cycle profiles and quantification of relative G1, S and G2/M populations in wild-type and *NFIA*-knockout MCF10A cells. Mean ± SD. \**p* < 0.05, \*\**p* < 0.01, by Welch’s t-test with Holm-Šidák correction. Ko, knockout; Log2FC, log2 fold change; FDR, false discovery rate; WT, wild type.

We therefore assessed cell-cycle distribution directly. *NFIA* knockout increased the proportion of cells in G2/M from 22.07% to 29.57%. This shift was accompanied by a reduction in the G1 fraction from 29.33% to 24.83% and a smaller reduction in the S-phase fraction from 37.77% to 35% (**Fig. 4D**). Together, these findings suggest that *NFIA* loss disrupts proliferative homeostasis in MCF10A cells, with reduced cell viability accompanied by an accumulation of cells in G2/M.

### *NFIB* maintains epithelial identity and limits migratory behaviour

*NFIB* deletion produced marked alterations in epithelial morphology and organization in our non-malignant and ER+ breast cancer models suggesting that *NFIB* is involved in modulating epithelial identity.

In MCF10A cells, *NFIB* knockout induced a mesenchymal-like phenotype characterized by elongated, spindle-shaped morphology and reduced cell-cell contacts, which were reversed upon stable *NFIB* re-expression (**Fig. 5A**). These phenotypic changes were accompanied by a coordinated epithelial-mesenchymal transition (EMT)-associated transcriptional pattern, characterized by reduced expression of epithelial genes and increased expression of mesenchymal genes, including downregulation of *CDH1* and upregulation of *CDH2*, *ZEB1* and *FN1* (**Fig. 5B**). To characterize the EMT-associated transcriptional changes more comprehensively, we cross-referenced the *NFIB*-dependent DEGs with EMT-related gene sets from MSigDB (45) and literature-curated EMT genes from dbEMT 2.0 (46). This integrated annotation identified 443 EMT-associated DEGs (**Supplementary Table S12**). NFIB ChIP-seq peaks were detected at regulatory regions assigned to 385 (86.9%) of these genes, including *CDH1*, *CDH2* and *ZEB1* (**Fig. 5C; Supplementary Table S12**). This overlap further supports a role for NFIB in regulating the EMT-associated transcriptional program and identifies putative direct targets within this program. Western blotting further confirmed loss of E-cadherin and increased vimentin protein abundance across independent *NFIB*-knockout clones (**Fig. 5D**).

**Fig. 5.**
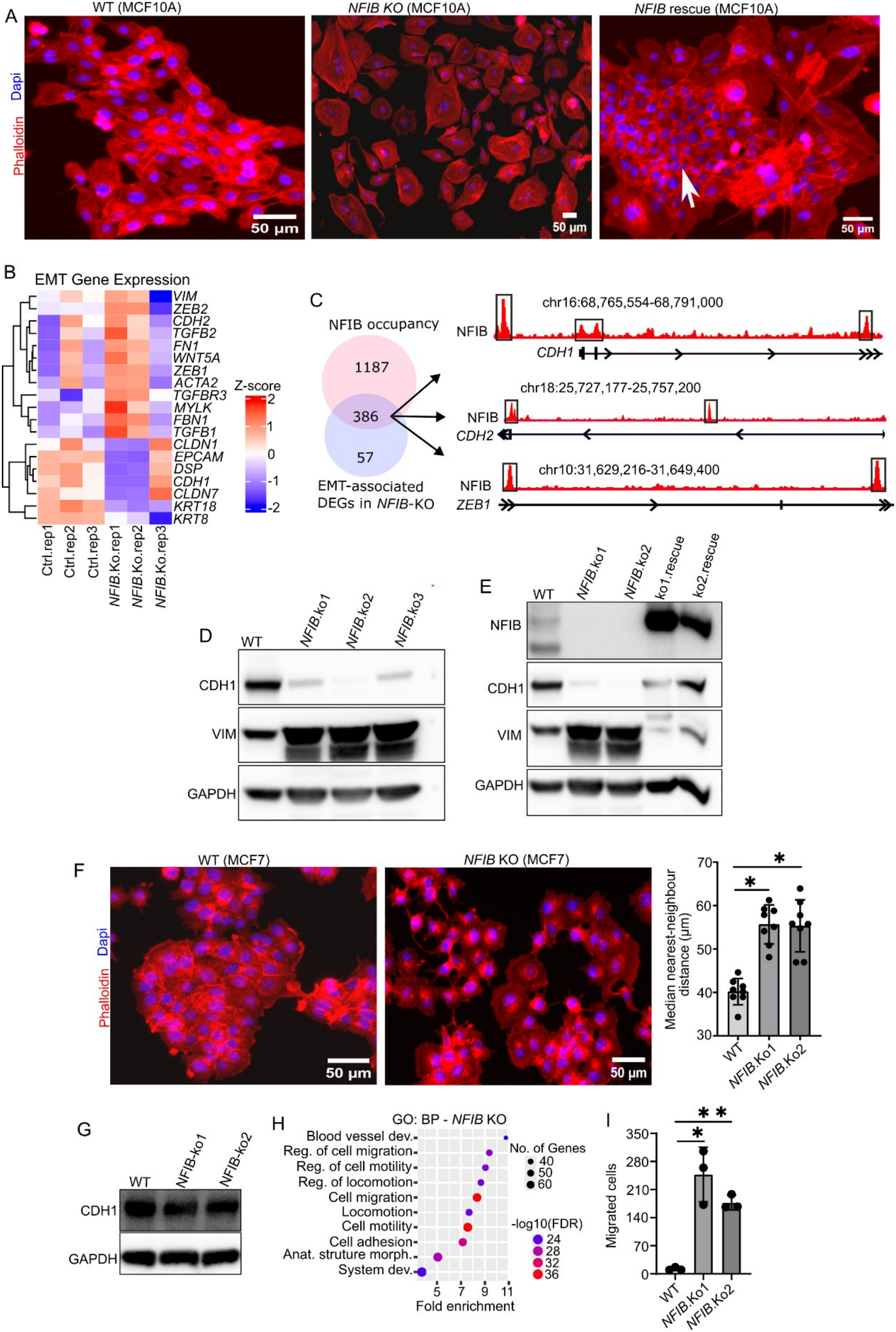
*NFIB* maintains epithelial identity and restrains an EMT-like program in MCF10A cells. (**A**) Representative fluorescence images of wild-type, *NFIB*-knockout, and *NFIB*-rescue MCF10A cells. F-actin is stained red and nuclei are counterstained blue. Scale bars, 50 μm. The white arrow marks a representative cell cluster in the *NFIB*-rescue condition. (**B**) Heatmap of representative EMT-associated genes altered after *NFIB* knockout. (**C**) **Left**, Venn diagram showing the overlap between EMT-associated differentially expressed genes and genes linked to NFIB ChIP-seq peaks in MCF10A cells. **Right**, genome-browser tracks showing NFIB occupancy at regulatory regions associated with CDH1, CDH2, and ZEB1; black boxes mark representative peaks. (**D**) Immunoblots of E-cadherin (CDH1) and vimentin (VIM) in wild-type and NFIB-knockout MCF10A cells. (**E**) Immunoblots of NFIB, CDH1, and VIM following NFIB re-expression in NFIB-knockout MCF10A cells. (**F**) **Left**, representative fluorescence images of wild-type and *NFIB*-knockout MCF7 cells. **Right**, quantification of median nearest-neighbor distance as a measure of cell dispersion. F-actin is stained red and nuclei are counterstained blue. Scale bars, 50 μm. Mean ± SD. \**p* < 0.05, Welch’s unpaired t-test with Holm-Šidák correction. (**G**) Immunoblot detection of CDH1 in wild-type and *NFIB*-knockout MCF7 clones. (H) Biological processes enriched among genes dysregulated in MCF7 cells lacking NFIB. (I) Quantification of Transwell migration of wild-type and *NFIB*-knockout MCF7 clones. Each point represents the mean of three replicates from one independent experiment, n = 3 per group. Mean ± SD. \**p* < 0.05, \*\**p* < 0.01, by Welch’s unpaired t-test with Holm-Šidák correction. EMT, epithelial-mesenchymal transition; KO, knockout; WT, wild type.

Consistent with the morphological rescue, stable *NFIB* re-expression in two independent knockout clones exhibiting the strongest EMT-like morphological phenotype restored E-cadherin protein abundance and reduced vimentin abundance (**Fig. 5E**), further demonstrating that the EMT-like changes were reversible and attributable to *NFIB* loss.

We next asked whether *NFIB* performs a similar function in ER+ breast cancer cells. In MCF7 cells, *NFIB* knockout also reduced cell-cell cohesion (**Fig. 5F**). This phenotype was also reproduced in a second ER+ breast cancer cell line T-47D upon *NFIB* deletion (**Supplementary Fig. S5A**). Although these cells did not undergo the complete EMT observed in MCF10A cells as supported by their retention of E-cadherin protein (**Fig. 5G**), GO analyses of genes differentially expressed in *NFIB*-null MCF7 cells highlighted selection of genes associated with adhesion-, extracellular-matrix, motility and migration (**Fig. 5H; Supplementary Table S11**). *NFIB* loss was also accompanied by reduced collagen gene expression and induction of extracellular-matrix-remodeling genes, including *MMP13*, *MMP16*, *ANXA1* and *RUNX2* (**Supplementary Fig. S5B**). Similar enrichment of epithelial-organization and extracellular-matrix pathways was also observed following *NFIB* loss in MCF10A and HCC70 cells (**Supplementary Tables S8; S13**). Consistent with these transcriptional changes, *NFIB*-deficient MCF7 cells displayed significantly increased migratory capacity in Transwell assays (**Fig. 5I**).

These findings indicate that *NFIB* broadly influences epithelial-organization program across mammary epithelial and breast cancer contexts, although the resulting cellular phenotype was most pronounced in MCF10A, MCF7, and T-47D cells.

Although *NFIA* loss did not induce a pronounced epithelial phenotype across all cell lines tested, transcriptomic analyses revealed consistent enrichment of adhesion- and extracellular matrix-associated pathways across MCF10A, MCF7 and HCC70 cell lines (**Supplementary Tables S7; S10; S14**) indicating pathway-level convergence with *NFIB*. However, analysis of MCF7 cells lacking *NFIA* revealed upregulation of genes that promote cell-cell (e.g., *CLDN4*, *CLDN9*, *CDH26*, *NECTIN4*) and cell-matrix (e.g., *COL6A1*, *COL6A2*, *COL7A1*, *COL18A1*) adhesion (**Supplementary Fig. S5C**), consistent with a shift toward an epithelial adhesion-associated transcriptional state. Whether these changes translate to altered cohesion or migration requires functional validation.

### *NFIB* sustains basal interferon-associated transcription in MCF7 cells

Analysis of DEGs in *NFIB*-null MCF7 cells identified significant enrichment of the MSigDB Hallmark interferon-α-response and interferon-γ-response gene sets (**Figure 6A**). This enrichment was notable in light of studies linking epithelial-mesenchymal plasticity to remodeling of cell-intrinsic interferon programs in mammary epithelial and breast cancer models (47,48), as well as evidence implicating NFI family members in cell-intrinsic interferon regulation (49–51). Prompted by this finding, we characterized the interferon-associated transcriptional changes more comprehensively by annotating DEGs involved in interferon production, signaling or transcriptional responses, based on their presence in the Hallmark gene sets and published evidence. This integrated annotation identified 63 interferon-associated genes. ChIP-seq detected NFIB occupancy at regulatory regions associated with 26 of these genes, 22 of which were downregulated following *NFIB* loss (**Fig. 6B; Supplementary Fig. S6**). These included *STAT1* and *IRF9*, which encode two of the three components of interferon-stimulated gene factor 3 (ISGF3). Among the remaining 37 genes without an associated NFIB peak, 34 were also downregulated, including the downstream ISGs *MX2*, *IFIT2*, *IFIT3*, and *OAS3* (**Supplementary Table S15**), reinforcing the highly coherent pattern of reduced expression observed across the interferon-associated genes. Together, these findings associate NFIB with the maintenance of basal interferon-related transcription through regulation of both individual ISGs and central components of the interferon-response machinery in MCF7 cells.

**Figure 6.**
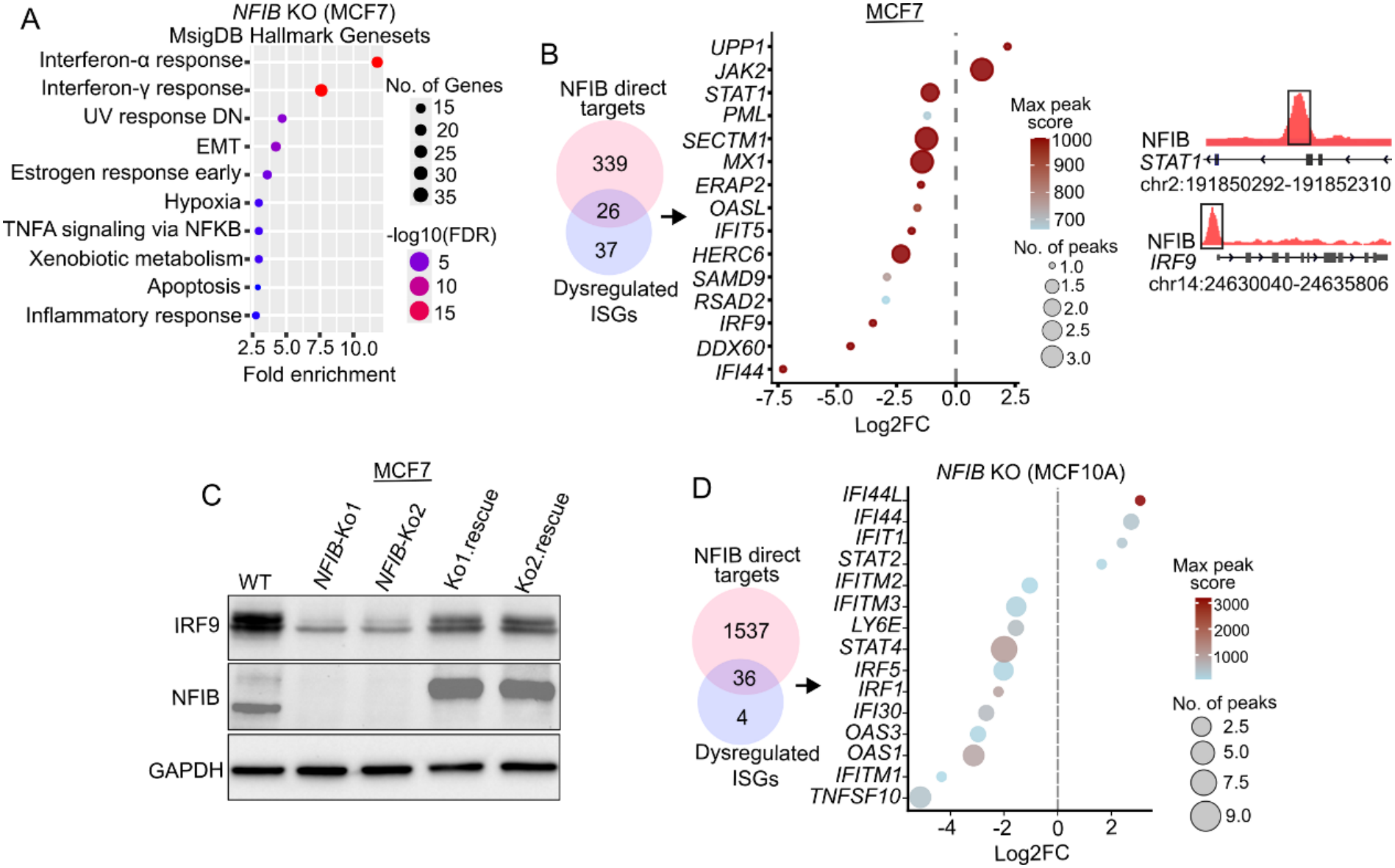
*NFIB* regulates basal interferon-associated transcription in ER+ breast cancer cells. (**A**) Significant enrichment of the MSigDB Hallmark interferon-α- and interferon-γ-response gene sets among DEGs following *NFIB* loss in MCF7 cells. (**B**) Integration of interferon-associated DEGs with NFIB ChIP-seq in MCF7 cells. **Left**, 26 of the 63 interferon-associated DEGs were associated with NFIB-occupied regulatory regions. **Middle**, predominant downregulation of selected NFIB-bound interferon-associated genes following NFIB loss. **Right**, NFIB occupancy at the STAT1 and IRF9 loci in wild-type MCF7 cells. (**C**) Immunoblot analysis showing reduced IRF9 abundance in two independent NFIB-knockout MCF7 clones and restoration following NFIB re-expression. (**D**) Integration of interferon-associated DEGs with NFIB ChIP-seq in MCF10A cells. **Left**, 36 of the 40 interferon-associated DEGs were associated with NFIB-occupied regulatory regions. **Right**, expression changes among selected NFIB-bound interferon-associated genes following NFIB loss.

Given its central role in ISGF3-dependent transcription and its strong downregulation at the mRNA level, *IRF9* was prioritized for protein validation. In agreement with the RNA-seq data, IRF9 protein abundance was markedly reduced in *NFIB*-null MCF7 cells and restored upon *NFIB* re-expression (**Fig. 6C**). These findings further support a potentially direct role for NFIB in maintaining the basal interferon-associated program in ER+ breast cancer cells.

We next assessed whether this program was similarly affected in other cellular contexts. In MCF10A cells, *NFIB* loss dysregulated 40 interferon-related transcripts, of which 36 were associated with NFIB-occupied regulatory regions (**Fig. 6D; Supplementary Fig. S6**). The NFIB-bound genes included *STAT2*, the third component of the ISGF3 complex, but expression changes were not uniformly suppressive. HCC70 cells did not recapitulate the MCF7 pattern. Thus, suppression of basal interferon-associated transcription following NFIB loss was most evident in MCF7 cells among the models tested. Collectively, these data indicate that NFIB influences epithelial interferon-associated program across non-tumorigenic and ER+ breast cancer cell contexts, with broad suppression of the program observed most clearly in MCF7 cells.

### *NFIA* and *NFIB* expression predicts clinical outcome in estrogen receptor-positive breast cancer

To assess clinical relevance, we analyzed recurrence-free survival (RFS) in ER+ breast cancer patients and compared the results with ER−/progesterone (PR)− tumors, with ER and PR status defined by immunohistochemistry. In ER+ cancer, low *NFIA* expression was associated with worse outcome (log-rank p = 0.015), whereas in ER−/PR− tumors it was associated with better outcome (log-rank p = 0.0071), consistent with context-dependent functions that differ between hormone-responsive and hormone-independent breast cancer states (**Fig. 7**). By contrast, low *NFIB* expression was associated with worse outcome in both ER+ (log-rank p = 0.024) and ER−/PR− disease (log-rank p = 0.0049), showing a concordant association across these receptor-defined subgroups (**Fig. 7**). These associations broadly support the clinical relevance of *NFIA* and *NFIB* expression in breast cancer.

**Fig. 7.**
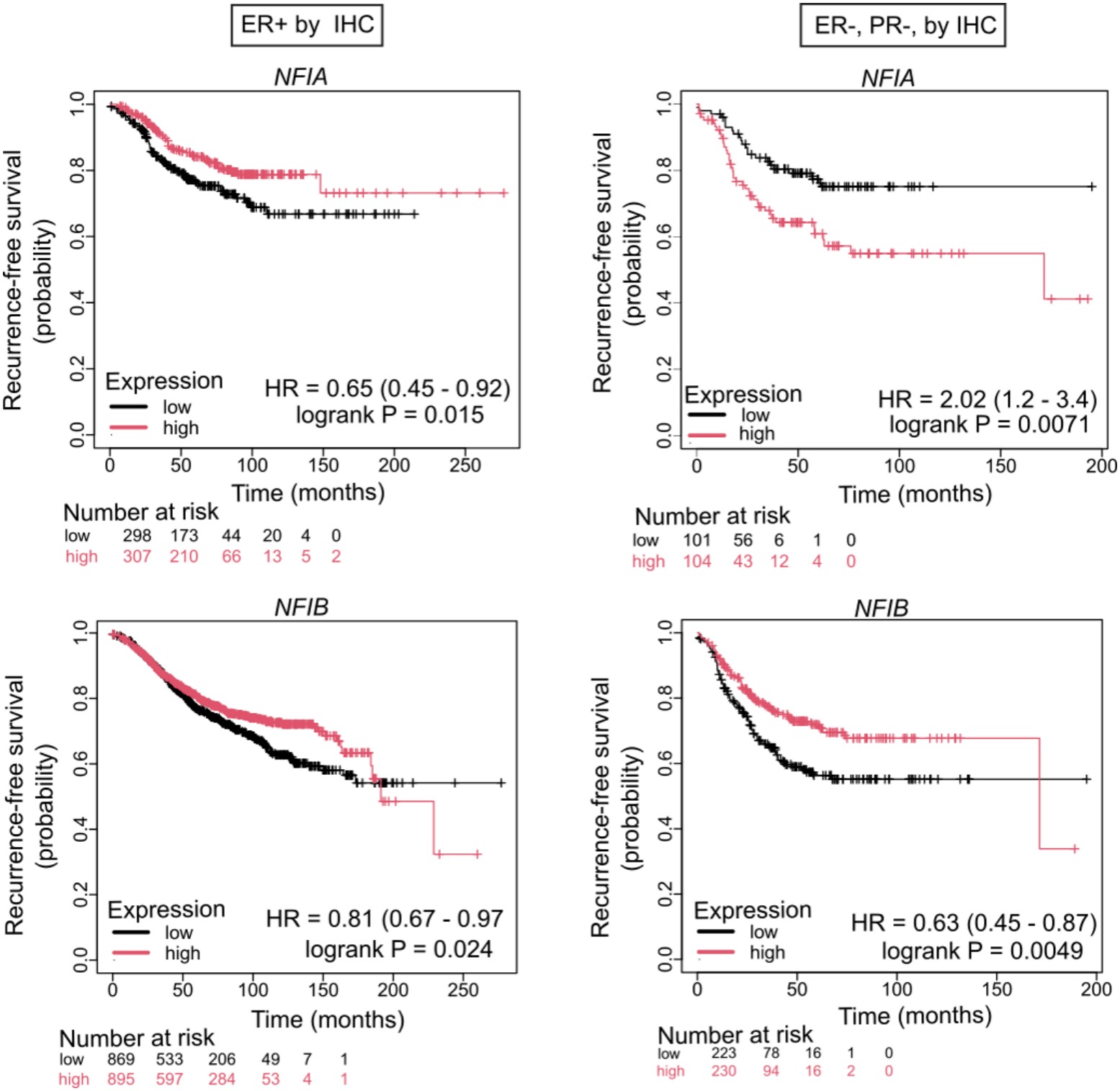
*NFIA* and *NFIB* expression associate with recurrence-free survival in breast cancer. Kaplan-Meier analysis of recurrence-free survival stratified by *NFIA* or *NFIB* expression in ER-positive breast cancer and ER-negative/PR-negative breast cancer, with receptor status defined by immunohistochemistry. E2, 17β-estradiol; ER, estrogen receptor; IHC, immunohistochemistry; PR, progesterone receptor.

## Discussion

This study establishes mammary-specific *Sleeping Beauty* (SB) transposon mutagenesis in estrogen-exposed ACI rats as a forward-genetic platform for identifying candidate genes involved in mammary tumorigenesis. Among 20 CIS genes identified, *Nfia* and *Nfib* were prioritized because of NFI-family enrichment and established links to mammary development and estrogen-responsive transcription. Their independent characterization revealed distinct cellular functions. *NFIA* loss altered cell-cycle-associated phenotypes and enhanced selected estrogen-induced transcripts, whereas NFIB loss impaired epithelial organization and reduced basal interferon-associated transcription in MCF7 cells. Together, these findings demonstrate the value of this screening platform for identifying candidate cancer drivers and implicate *NFIA* and *NFIB* in distinct cellular processes through which their disruption may support estrogen-driven mammary tumorigenesis.

The ACI rat is well suited to studying estrogen-associated mammary carcinogenesis because chronic 17β-estradiol exposure produces hormone-responsive tumors with features of human luminal breast cancer (9,11,52–56). Mammary-specific SB mobilization adds a forward-genetic approach to this established hormonal model. In our study, the SB-active, estrogen-treated cohort developed mammary tumors that retained luminal and estrogen-responsive transcriptional features. No palpable mammary tumors were detected in the estradiol-treated wild-type controls during follow-up. The reason for the difference from the previously reported ACI response remains unclear. The recovery of recurrent insertion sites from the SB-induced tumors demonstrates the utility of this platform for candidate gene discovery under chronic 17β-estradiol exposure.

A striking feature of the screen was the concentration of CIS genes on RNO5, a chromosome previously linked to estrogen-induced mammary cancer susceptibility and recurrently lost in this model (11). Earlier studies identified broad EMCA loci and recurrent chromosome 5 loss but could not resolve the specific genes under selection. Our SB screen refined these intervals to discrete candidate driver genes for follow-up of the EMCA loci. The donor transposon array was mapped to RNO1, making local hopping (28,29) an unlikely explanation for the RNO5 clustering. Many of the candidates exhibit concordant alterations in human primary luminal tumors, and several, including *ARID1A* (33,57,58), *PADI4* (35), *SH3GL2* (34), and *NFIB* (40–42) have independent functional support in breast cancer biology, further supporting biological relevance.

The human copy-number and expression findings suggest that some RNO5 CIS genes may act as haploinsufficient tumor suppressors. Shallow deletions were common and associated with reduced mRNA abundance, whereas deep deletions were uncommon. Several candidates, including *ARID1A* (59), *RERE* (60,61), *NFIA* (62,63) and *NFIB* (64), also show developmental haploinsufficiency, demonstrating sensitivity to reduced dosage outside cancer. More directly, monoallelic *Arid1a* loss and reduced expression were implicated in mammary tumorigenesis in the Chaos3 model, where restoring expression impaired tumor formation (65). A large mammary SB screen likewise identified predominantly single-allele disruptions and demonstrated conditional haploinsufficient tumor suppression involving *Nf1* and *Trps1* (66). These precedents, together with our insertion patterns and comparative human findings, suggest that partial reduction of CIS gene dosage may be selected for during estrogen-driven mammary tumorigenesis.

The nuclear family I (NFI) transcription factors regulate mammary gland development and have context-dependent roles in cancer (20–23). Recurrent insertions consistent with *Nfia* and *Nfib* disruption in rat tumors, together with lower mRNA abundance of their human orthologues in luminal tumors with shallow deletions, suggest that NFI dosage may influence mammary tumorigenesis. Complete *NFIA* loss enhanced the induction of selected E2-responsive transcripts and increased the abundance of epithelial adhesion-associated transcripts in MCF7 cells. In MCF10A cells, it reduced cell viability and increased the G2/M fraction. These findings raise the possibility that reduced *NFIA* dosage favors tumor growth. However, partial-loss and in vivo functional experiments are required to establish haploinsufficient tumor-suppressor activity. Haploinsufficient tumor-suppressor effects have been described for other SB-screen candidates, including *Wac* in a *Pten*-deficient prostate cancer model (67).

Disruption of mammary epithelial organization can contribute to early tumor development, and cells can disseminate from early mammary lesions while retaining epithelial features (68,69). In a transcriptomic study of microdissected human ductal lesions, *NFIB* was the most significantly differentially expressed gene in very early ductal carcinoma in situ (DCIS) compared with non-neoplastic ductal epithelium, with lower expression in DCIS (70). EMT-associated signatures were also detected at early and late positions along the inferred progression trajector. Furthermore, *NFIB* had previously been nominated as a candidate EMT-associated transcription factor in TGF-β-induced EMT in MCF10A cells (71). Here, we report that *NFIB* loss induced an EMT-like phenotype in these cells and that re-expression reversed the phenotype. In ER+ MCF7 cells, *NFIB* loss reduced cell-cell cohesion and increased migration, with less extensive phenotypic changes.

The MCF10A phenotype is consistent with evidence that *NFIB* restrains TGF-β-induced EMT in lung epithelial models (72). However, in melanoma, gastric and colorectal cancer cells, *NFIB* has been shown to promote EMT-associated changes (73–75), suggesting that its effects on epithelial plasticity depend on cellular context. The reduction in *NFIB* expression in early DCIS, together with the loss of cohesion and increased migration observed in MCF7 cells, raises the possibility that reduced *NFIB* dosage could increase motility during estrogen-driven mammary tumorigenesis without inducing a full EMT.

ERα drives the growth of luminal breast cancer, and factors that modulate its transcriptional activity can alter dependence on estrogen (31). *NFIB* has previously been identified as an E2-responsive gene (38), and our qPCR analysis showed that E2 reduced *NFIB* mRNA levels in MCF7 cells. Campbell and colleagues previously showed that NFIB associates with ERα through FOXA1 and represses ERα transactivation in an FGFR2-modulated network (31). Basal *NFIB* may therefore restrain ERα output, and reduced *NFIB* dosage could release this restraint during the development and progression of estrogen-driven breast tumors. Furthermore, *NFIB* promotes proliferation and survival in MCF7 cells (41), with overexpression supporting proliferation under estrogen depletion (31). *NFIB* also promotes survival in TP53-mutant triple-negative breast cancer (40) and breast cancer metastatic colonization through ERO1A (42). Together, our findings and previous reports in MCF7 cells suggest a possible biphasic relationship between *NFIB* dosage and tumor-associated phenotypes in ER+ breast cancer, with both loss and overexpression potentially promoting these features

Type I interferon responses can restrain breast tumor growth, and ERα signaling can attenuate these responses (76). *NFIB* has previously been linked to interferon production, interferon-associated gene expression and related inflammatory signaling in viral infection, fibrosis, cytokine-treated microglia and cancer (49,77,78). In an antiviral model, *NFIB* was shown to promote *IFNB* transcription (49). Our findings extend this work to basal interferon-associated transcription in mammary cells. *NFIB* deletion altered interferon-stimulated gene (ISG) expression in both MCF10A and MCF7 cells, with the clearest coordinated reduction in MCF7 cells. In these cells, *NFIB* loss reduced *IRF9*, *STAT1* and multiple ISG transcripts, and *NFIB* re-expression restored IRF9 protein. IRF9 can regulate ISG transcription as part of ISGF3 or through STAT2-IRF9 complexes that sustain basal expression of some ISGs (79,80). *NFIB* may therefore influence basal ISG expression through its effect on IRF9 abundance, while its occupancy near several affected ISGs suggests a possible direct contribution at individual loci. Interferon programs have also been linked to epithelial plasticity (47,48), and the paralogous transcription factor NFIC1 limits MCF7 migration and invasion through interferon-dependent JAK-STAT signaling (50). Reduced basal ISG expression could therefore contribute to the loss of cohesion and increased migration observed after *NFIB* loss. Because E2 lowered *NFIB* mRNA in MCF7 cells, it remains an open question whether *NFIB* downregulation contributes to ERα-mediated attenuation of type I interferon responses. This possibility is relevant to the low immune infiltration of many ER+ breast tumors, given evidence that ERα can suppress antigen presentation and immune recognition (76,81). Whether reduced *NFIB* contributes to this immune phenotype or influences response to immune checkpoint blockade remains an open question.

We do acknowledge some limitations of this study. SB mutagenesis in epithelial cells preferentially identifies genes selected through disruptive insertions (19,82–86), and therefore activating oncogenic events may be underrepresented in this model. In addition, our mechanistic studies used complete CRISPR knockout, whereas the SB screen predominantly selected partial loss-of-function events. Future studies should determine how partial reduction of *NFIA* and *NFIB* dosage influences tumor initiation and progression in vivo.

In summary, we demonstrated that mammary-specific Sleeping Beauty mutagenesis in estradiol-exposed ACI rats can identify candidate genes within mapped RNO5 susceptibility regions. Several human orthologues showed shallow deletions associated with lower mRNA abundance in luminal breast tumors, raising the possibility that partial dosage reduction contributes to estrogen-driven mammary tumorigenesis. We showed that *NFIA* loss altered cell-cycle phenotypes in MCF10A cells and increased the expression of selected ER target genes after estradiol stimulation in MCF7 cells. Loss of *NFIB* disrupted epithelial organization in MCF10A cells and reduced cell-cell cohesion, increased migration, and lowered basal interferon-associated transcription in MCF7 cells. Given prior nomination of *NFIB* as a therapeutic target in ER+ breast cancers, these effects highlight the importance of testing how the extent of *NFIB* suppression and the tumor context shape its consequences. They also raise the question of whether low *NFIB* expression in ER+ tumors is associated with weaker immune recognition or reduced benefit from immune checkpoint blockade.

## Notes

### Competing Interest Statement

The authors have declared no competing interest.

