## Supplementary Figures S1-S6 for "An in vivo *Sleeping Beauty* transposon screen in ACI rats links *NFIA* and *NFIB* to estrogen-driven mammary tumorigenesis"

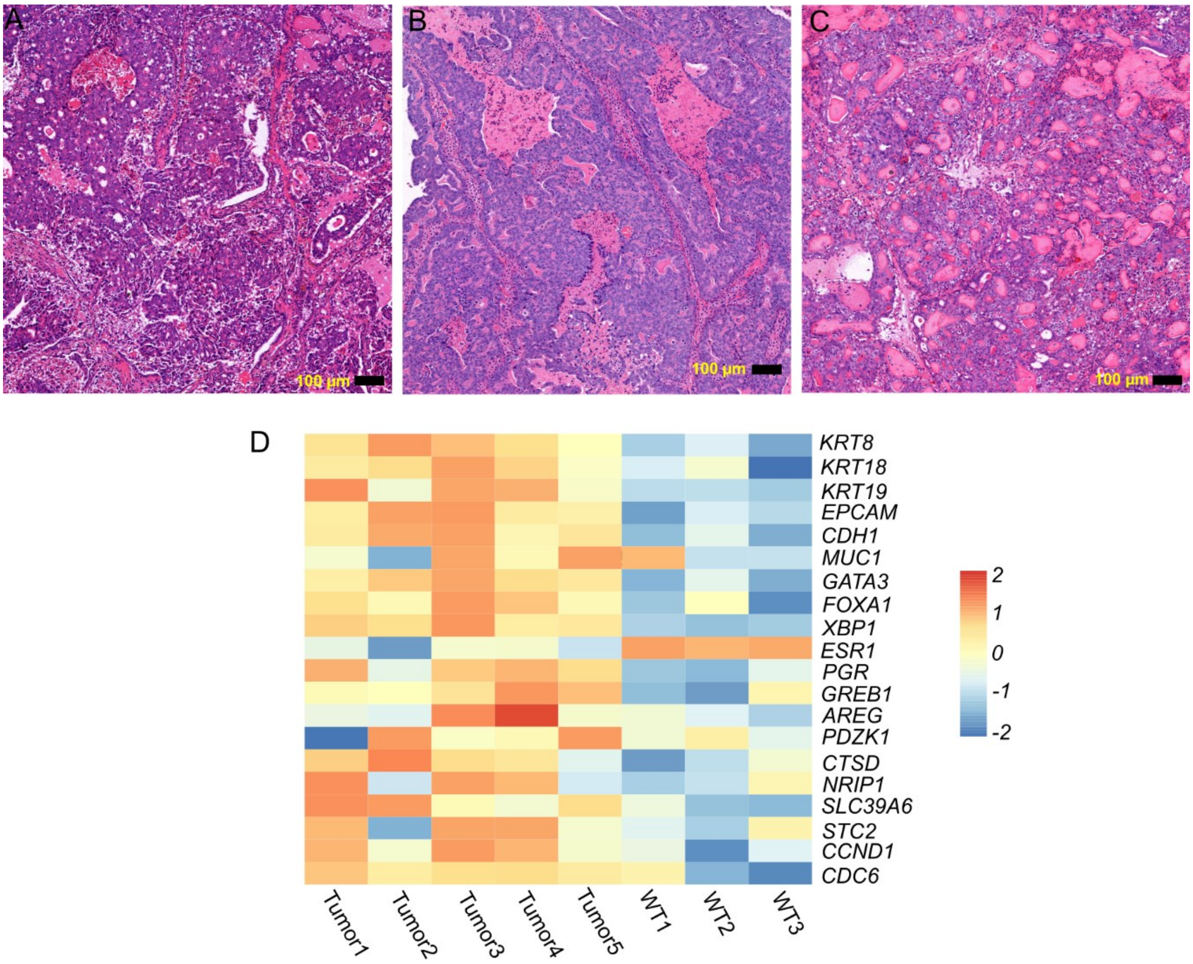


**Supplementary Figure S1**. Characterisation of Sleeping Beauty-induced rat mammary tumours. (**A-C**) Representative haematoxylin and eosin-stained sections from three independent Sleeping Beauty (SB)-induced rat mammary tumors. Scale bars, 100 µm. (**D**) Expression of luminal epithelial and oestrogen-response genes in five SB-induced mammary tumors and three wild-type rat mammary tissues, showing a luminal-like gene-expression signature.

### Rattus norvegicus strain mixed chromosome 1, Rnor_6.0

**Sequence ID:** ref|NC_005100.4|**Length:** 282763074**Number of Matches:** 1

**Related Information**

PubChem BioAssay-bioactivity screening

Map Viewer-aligned genomic context

**Range 1: 265469501 to 265469621**GenBankGraphics

Alignment statistics for match #1

| Score | Expect | Identities | Gaps | Strand |
| --- | --- | --- | --- | --- |
| 219 bits(118) | 2e-54 | 120/121(99%) | 0/121(0%) | Plus/Minus |

**Features:**

49162 bp at 5' side: F-box/WD repeat-containing protein 4

23503 bp at 3' side: fibroblast growth factor 8 precursor

```
Query  52         TCACTGGCCGTCGTTTTACAACGTCGTGACTGGGAAAACCCTGGCGTTACCCAACTTAAT  111
                  ||||||||||||||||||||||||||||||||||||||||||||||||||||||||||||
Sbjct  265469621  TCACTGGCCGTCGTTTTACAACGTCGTGACTGGGAAAACCCTGGCGTTACCCAACTTAAT  265469562

Query  112        CGCCTTGCAGCACATCCCCCTTTCGCCAGCTGGCGTAATGGCGAAGAGGCCCGCACCGAT  171
                  ||||||||||||||||||||||||||||||||||||||| ||||||||||||||||||||
Sbjct  265469561  CGCCTTGCAGCACATCCCCCTTTCGCCAGCTGGCGTAATAGCGAAGAGGCCCGCACCGAT  265469502

Query  172        C  172
                  |
Sbjct  265469501  C  265469501
```

**Supplementary Figure S2**. Identification of the T2/Onc donor integration site in the rat genome. BLAST alignment of the amplified T2/Onc-rat genomic junction sequence to *Rattus norvegicus* chromosome 1 (Rnor_6.0), localising the donor integration site between *Fbxw4* and *Fgf8*.

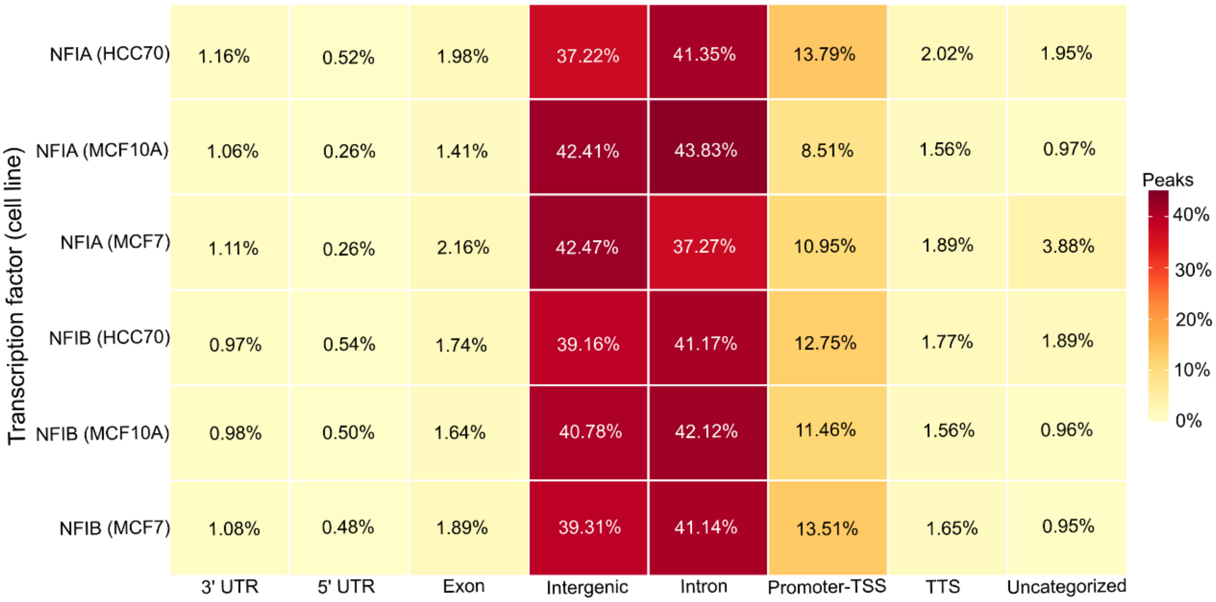



**Supplementary Figure S3**. Genomic distribution of NFIA and NFIB ChIP-seq peaks across MCF10A, MCF7, and HCC70 cell lines. Heatmap showing the percentage of peaks assigned to each genomic annotation category within each transcription factor-cell line combination.

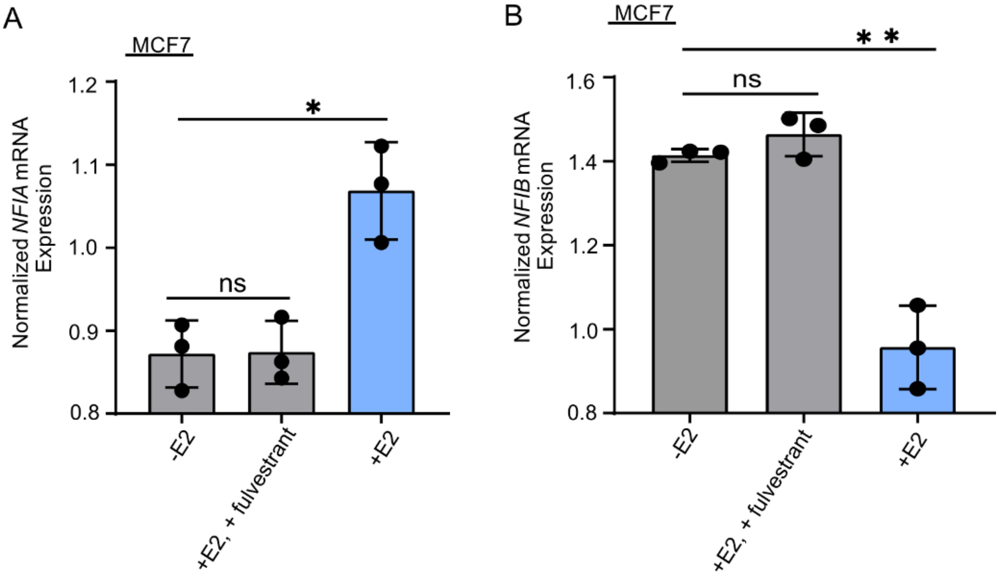


**Supplementary Figure S4:** *NFIA* and *NFIB* show transcriptional response to estrogen stimulation**.** (A, B) qPCR analysis of *NFIA* and *NFIB* mRNA abundance in MCF7 cells under 17β-estradiol stimulation in MCF7 cells. Bars represent mean ± SD of expression values from 3 biological replicates. Statistical significance was determined using Student’s t-test, *$p < 0.05$, **$p < 0.01$, ns, not significant.

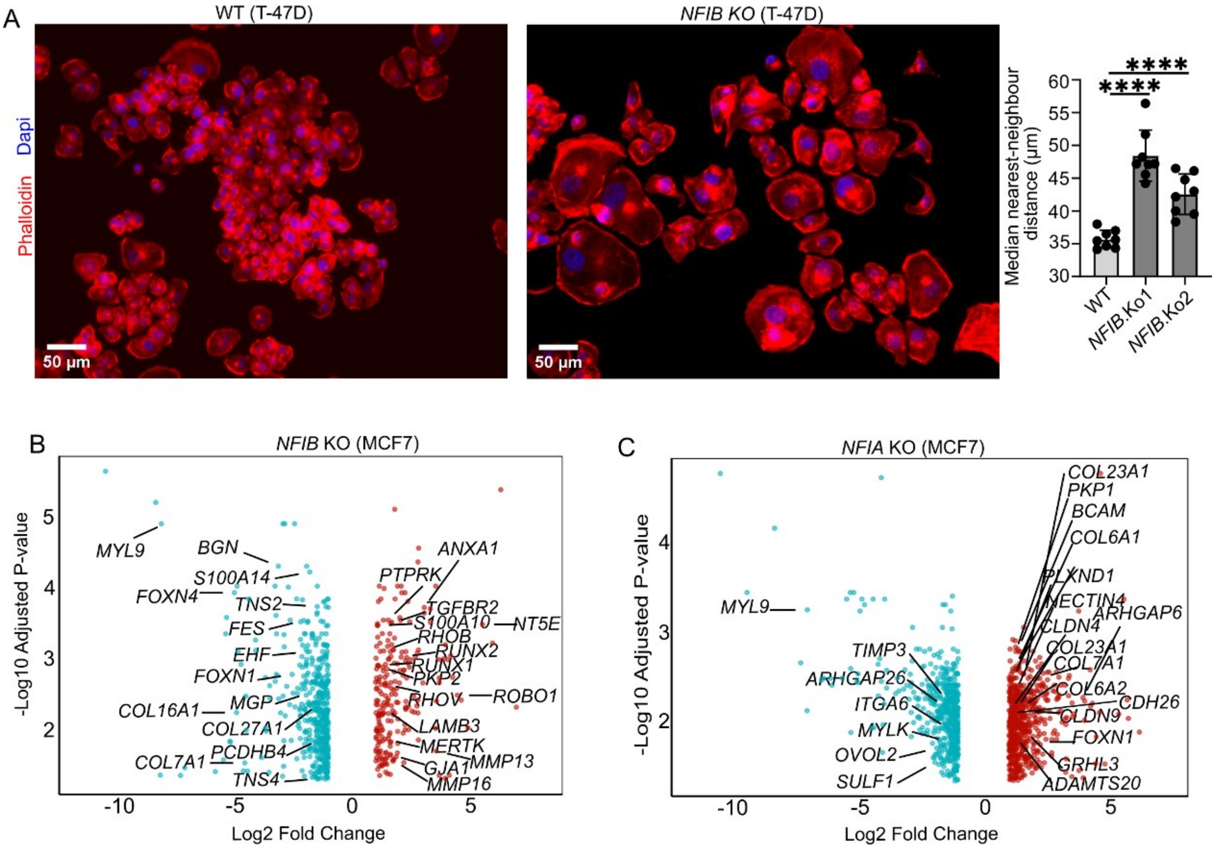


**Supplementary Figure S5**. *NFIB* loss alters cell-cell organization and extracellular-matrix-associated transcription. (**A**) Left, representative fluorescence images of wild-type and *NFIB*-knockout T-47D cells stained with phalloidin for F-actin (red) and counterstained with DAPI (blue). Scale bars, 50 µm. Right, quantification of median nearest-neighbour distance as a measure of cell-cell contact. Data are presented as mean ± SD. ****$p < 0.0001$, Welch’s unpaired t-test with Holm-Šidák correction. (**B**) Volcano plot of differentially expressed genes following *NFIB* loss in MCF7 cells, highlighting selected extracellular-matrix-related genes. (**C**) Volcano plot of differentially expressed genes following *NFIA* loss in MCF7 cells, highlighting selected epithelial and cell-matrix adhesion-associated genes.

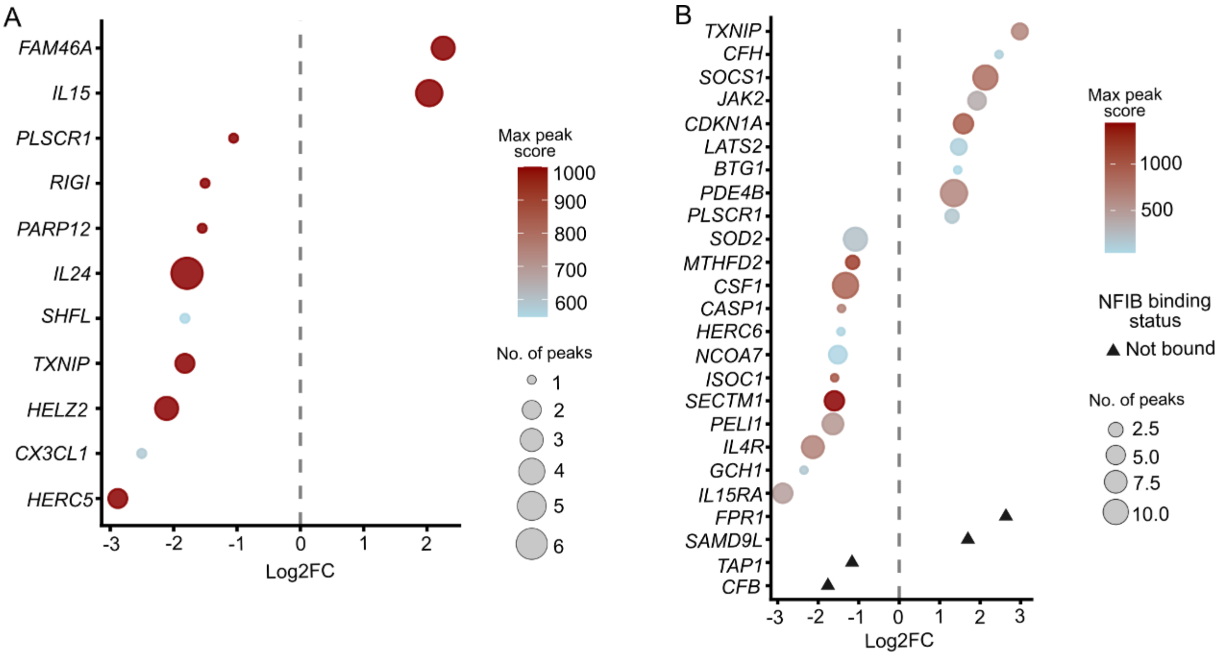


**Supplementary Figure S6**. Expression changes in additional interferon-associated DEGs linked to NFIB-occupied regulatory regions in MCF7 and MCF10A cells. (**A**) Predominant downregulation following *NFIB* loss in MCF7 cells. (**B**) Expression changes following *NFIB* loss in MCF10A cells.
