## Supplementary_Tables_S1-S5 for "An in vivo *Sleeping Beauty* transposon screen in ACI rats links *NFIA* and *NFIB* to estrogen-driven mammary tumorigenesis"

**Supplementary Table S1**: Cell line-optimised settings for Neon electroporation.

| Cell line | Pulse voltage (V) | Pulse width (ms) | Pulse number |
| --- | --- | --- | --- |
| MCF10A | 1300 | 20 | 3 |
| MCF7 | 1050 | 30 | 3 |
| T-47D | 1100 | 20 | 3 |
| HCC70 | 1050 | 30 | 3 |

**Supplementary Table S2**: Oligonucleotides used in this study

| Name | Sequence (5′–3′)→ |
| --- | --- |
| SgRNA | |
| *NFIA*_sg1 | ACTTAGCAATTCATCCTTCA |
| *NFIA*_sg2 | GTTGAACCATGTGTAGGCAA |
| *NFIB*_sg1 | TTATCCAATCCCGACCAGAA |
| *NFIB*_sg2 | CTCCATCGGTACTTTCCAAG |
| **PCR primers for screening CRISPR-edited regions** | |
| *NFIA*_forward | TTAAGGTGACCCGCTGAAG |
| *NFIA*_reverse | GGTCCAACCTCCAGACTTTATC |
| *NFIB*_forward | AGGATGAAGAAAGAGCAGTC |
| *NFIB*_reverse | AAGAACAATCTGCTCCTACC |
| **Primers for Sanger sequencing of CRISPR-edited regions** | |
| *NFIA*_seq | TTAAGGTGACCCGCTGAAG |
| *NFIB*_seq | AAGAACAATCTGCTCCTACC |
| **Primers for gene-expression qPCR** | |
| *GAPDH*_Forward | CCTCCTGTTCGACAGTCAG |
| *GAPDH*_Reverse | GCCCAATACGACCAAATCC |
| *MEGF9*_Forward | AGTTGCGATGCCCTCACAG |
| *MEGF9*_Reverse | GCCTGTAGATGTCACTGCTG |
| *NFIA*_forward | CATGAAGTGGAGCCAGGAATGC |
| *NFIA*_reverse | GGCTGCTGAAACCAGACTTC |
| *NFIB*_forward | GAGTATCCAGAACGCCCATAAC |
| *NFIB*_reverse | TTGCTGCTTGGTGGAGAAG |
| *CCND1*_forward | CAGAGGCGGAGGAGAACAAAC |

| | |
|---|---|
| *CCND1*_reverse | ATGGAGGGCGGATTGGAAATG |
| *GREB1*_forward | AGGAGGGCTGGAAACAAATG |
| *GREB1*_reverse | ATGGGCTCGTTGGAAATGG |
| *MYC*_forward | AGCGACTCTGAGGAGGAAC |
| *MYC*_reverse | TGTGAGGAGGTTTGCTGTG |
| *TFF1*_forward | GAGCAGAGAGGAGGCAATG |
| *TFF1*_reverse | AACCACAATTCTGTCTTTCACG |
| *Nfia*_forward | GCACATCCTCTACCAGCTCTAC |
| *Nfia*_reverse | TTGGCCTGTGTAAAATGGTTCTTC |
| *Nfib*_forward | CCGGAGTCTTCAACGTATCAG |
| *Nfib*_reverse | GGTTCACGCCAGAGTTCATG |
| *Gapdh*_forward | ATCCTGGGCGGTACAACTC |
| *Gapdh*_reverse | TCTATGAGACGAGGCTGCTGAA |
| **ChIP-qPCR primers** | |
| *GCHFR*_forward | CAGGTTCCATCCATTCAGTCAC |
| *GCHFR* _reverse | CCGCAGGAAAGTCTGTAAAG |
| *BRINP1*_forward | ACCTACCCTACTGCGAAATG |
| *BRINP1*_reverse | TGATGTAGAACTGCCTCTTGG |
| **Rat genotyping primers** | |
| SB100X_forward | ATGGGAAAATCAAAAGAAATCAGCCA |
| SB100X_reverse | CTAGTATTTGGTAGCATTGCCTTTAA |
| T2/Onc_forward | CATCGCGCGTTAAGATACATTGA |
| T2/Onc_reverse | AGCCATACCACATTTGTAGAGGT |
| **Primers and adapter oligonucleotides for identifying the transgene donor chromosome** | |
| SPLNK-GATC-TOP | GATCCCACTAGTGTCGACACCAGTCTCTAATTTTTTTTT<br>T CAAAAAAA |
| SPLNK-BOT | CGAAGAGTAACCGTTGCTAGGAGAGACCGTGGCTGAA<br>T GAGACTGGT GTCGACACTAGTGG |
| Hmsp1 (PCR 1-fw) | CGAAGAGTAACCGTT GCTAGGAGAGACC |
| Hmsp2 (PCR 2-fw) | GTGGCTGAATGAGACTGGTGTCGAC |
| T-Bal-rev (PCR 1-rev) | AAAGCCATGACATCATTTTCTGGAATT |
| T-Bal (PCR 2-rev) | CTTGTGTCATGCACAAAGTAGATGTCCT |

| **Primer, probe and target sequences for T2/Onc copy-number quantification by ddPCR** | |
| --- | --- |
| RIR_forward | GAATGTGATGAAAGAA ATAAA |
| RIR_reverse | AGTTTACATACACCTTAGCC |
| Probe | FAM-TGGTGATCCTAACTGACCTAAGACAGG |
| *Th* target sequence | CCAGACACAGCAGCTGTGCAGCCCTACCAA<br>GATCAAACCTACCAGCCTGTGTACTTTGTGT<br>CCGAGAGCTTCAATGACGCCAAGGACAAGC<br>TCAGGTGCGTGAACCCTTCATGAGCCAGCCCC |

**Supplementary Table S3**: List of antibodies used in this study

| Antibody | Type | Working Dilution in western blot | Catalog #, Manufacturer |
| --- | --- | --- | --- |
| Anti-NFIA | Primary | 1:700 | HPA006111, Sigma-Aldrich |
| Anti-NFIB | Primary | 1:1000 | HPA003956, Sigma-Aldrich |
| Anti-CDH1 | Primary | 1:2000 | 20874-1-AP, Proteintech |
| Anti-VIM | Primary | 1:1500 | 10366-1-AP, Proteintech |
| Anti-IRF9 | Primary | 1:1000 | 14167-1-AP, Proteintech |
| Anti-GAPDH [GT239], | Primary | 1:5000 | GTX627408, GeneTex |
| Goat anti-Mouse IgG (H+L) HRP | Secondary | 1:20000 | 31432, Thermo Fisher |
| Goat anti-Rabbit IgG (H+L) HRP | Secondary | 1:40000 | 31462, Thermo Fisher |

**Supplementary Table S4**. CIS genes with estradiol-responsive expression in ER-positive mammary cells.

| Gene | Direction of E2 regulation | Mean fold change ± SD | Source |
| --- | --- | --- | --- |
| *NFIA* | induced | see Supplementary Fig. S4A | This study |
| *MEGF9* | repressed | 0.28 ± 0.06 | This study |
| *FAF1* | repressed | 0.84 ± 0.03 | This study |
| *NFIB* | repressed | see Supplementary Fig. S4B | literature; reproduced in this study |
| *LYN* | repressed | not quantified here | Literature |
| *ZNF292* | repressed | not quantified here | Literature |
| *RERE* | repressed | not quantified here | Literature |

**Supplementary Table S5**. All common insertion site (CIS) candidate genes ranked by clonal selection score in SB tumors.

| Gene | # of samples | Mean reads | Frequency | log10(mean reads) | CSS | Rank |
|---|---|---|---|---|---|---|
| *Nfib* | 52 | 12537 | 0.9455 | 4.0982 | 3.8747 | 1 |
| *Cdk5rap2* | 50 | 13198 | 0.9091 | 4.1205 | 3.7459 | 2 |
| *Lyn* | 40 | 18314 | 0.7273 | 4.2628 | 3.1002 | 3 |
| *Arid1a* | 42 | 8689.3 | 0.7636 | 3.939 | 3.008 | 4 |
| *Astn2* | 45 | 4463.2 | 0.8182 | 3.6496 | 2.9861 | 5 |
| *Bnc2* | 45 | 3026.8 | 0.8182 | 3.481 | 2.8481 | 6 |
| *Faf1* | 44 | 2822.6 | 0.8 | 3.4506 | 2.7605 | 7 |
| *Adamtsl1* | 40 | 5451.1 | 0.7273 | 3.7365 | 2.7174 | 8 |
| *Brinp1* | 43 | 2378 | 0.7818 | 3.3762 | 2.6396 | 9 |
| *Med14* | 38 | 6241.8 | 0.6909 | 3.7953 | 2.6222 | 10 |
| *Rere* | 37 | 3198.2 | 0.6727 | 3.5049 | 2.3578 | 11 |
| *Sh3gl2* | 37 | 2678.1 | 0.6727 | 3.4278 | 2.306 | 12 |
| *Megf9* | 38 | 1478.3 | 0.6909 | 3.1698 | 2.19 | 13 |
| *Nfia* | 35 | 2737.7 | 0.6364 | 3.4374 | 2.1874 | 14 |
| *Zfp292* | 33 | 2126.2 | 0.6 | 3.3276 | 1.9966 | 15 |
| *Trps1* | 31 | 1963.3 | 0.5636 | 3.293 | 1.856 | 16 |
| *Lpp* | 29 | 1542.8 | 0.5273 | 3.1883 | 1.6811 | 17 |
| *Arl15* | 32 | 327.22 | 0.5818 | 2.5148 | 1.4632 | 18 |
| *Proser2* | 39 | 44.128 | 0.7091 | 1.6447 | 1.1663 | 19 |
| *Padi4* | 32 | 3.844 | 0.5818 | 0.5848 | 0.3402 | 20 |
