## Supplementary methods for "An in vivo *Sleeping Beauty* transposon screen in ACI rats links *NFIA* and *NFIB* to estrogen-driven mammary tumorigenesis"

### Rat genotyping

Ear biopsies were lysed in alkaline lysis reagent (25 mM NaOH and 0.2 mM EDTA) at 98 °C for 1 h. Lysates were neutralised with equal volume of 40 mM Tris-HCl and used as template for genotyping PCR. PCR was performed with OneTaq 2x Master Mix (Cat. #M0482S, New England Biolabs) according to the manufacturer’s instructions using 200 nM of forward and reverse primers. Primer sequences are provided in **Supplementary Table S2**.

### Transgene characterization

The donor chromosome for the T2/Onc was mapped by splinkerette PCR followed by Sanger sequencing. Genomic DNA from ear biopsies was digested with BglII or EcoNI to recover the left and right transposon–genome junctions. Digested DNA was ligated to splinkerette adaptors, amplified by nested PCR first using adaptor primers, and then, T2/Onc primers, gel purified, cloned into pJET, and Sanger sequenced using vector primers. Primer and adapter sequences are listed in **Supplementary Table S2**.

T2/Onc transgene copy number was measured by duplex droplet digital PCR (ddPCR). Genomic DNA was digested with HindIII-HF for 1 h at 37 °C and diluted to 15 ng/µL. Approximately 15 ng of digested DNA was analysed using probe-based assays targeting the T2/Onc right inverted repeat (RIR) and the single-copy rat *Th* reference gene. The T2/Onc primers and probe are listed in **Supplementary Table S2**. A custom primer–probe mix for *Th* was designed and supplied by Bio-Rad (cat. #10042961) based on the target sequence provided in **Supplementary Table S2**. Reactions were prepared using ddPCR Supermix for Probes (Bio-Rad, cat. #186-3026) and run on the QX200 system according to the manufacturer’s instructions. Droplet fluorescence was analysed using QuantaSoft (Bio-Rad) to determine T2/Onc copy number relative to *Th*.

### Preparation of estradiol implants

Silastic tubing was cut into 3 cm segments, sealed at one end with medical adhesive silicone, filled with 27.5 mg 17β-oestradiol, sealed, and cured overnight at room temperature. Implants were sterilised with tincture of iodine and equilibrated in PBS overnight at 4 °C before surgery.

### Excision PCR

Genomic DNA was isolated from tissues using the DNeasy Blood and Tissue Kit (cat. #69504, Qiagen). PCR was performed with OneTaq 2x Master Mix according to the manufacturer’s instructions with primers flanking the T2/Onc donor locus.

### Transposon insertion library preparation

Tumor genomic DNA was isolated using the GeneJET Genomic DNA Purification Kit (Cat. #K0721, Thermofisher). Approximately 1 µg DNA was sheared on a Covaris ultrasonicator to an average size of about 500 bp. Fragmented DNA was end-repaired, purified with AMPure XP beads (Cat. #A63881), dA-tailed, and ligated overnight to annealed TruSeq-compatible adaptors.

Two rounds of PCR were used to enrich transposon–genome junctions and add Illumina-compatible adaptor sequences and sample indices. The first PCR used an adaptor-specific primer and a transposon-specific primer. The nested PCR used indexed primers compatible with Illumina sequencing. Libraries were purified, size-selected from 200 to 500 bp using agarose gel purification, assessed using the Agilent High Sensitivity DNA Kit (Cat. #5067-4626), pooled, and sequenced at the Max Delbruck Center sequencing facility with 75 bp single-end reads.
